# An *in vitro* and *in vivo* N-glycoproteome Turnover Atlas Decodes Functional Glycan States

**DOI:** 10.64898/2026.12.28.777120

**Authors:** Yi Di, Chao Liu, Wenxue Li, Yuzhuo Gu, Shisheng Wang, Yin Wu, Xuanfei Song, Abhijit Dasgupta, Shuo Qian, Delyar Khosroabadi, Yun Yang, Yun Jiao, Junmin Peng, Eugenio F. Fornasiero, Jicong Zhang, Yansheng Liu

## Abstract

Glycoproteomics focused on abundance measurements cannot distinguish N-glycan processing intermediates from states retained on mature proteins. Using metabolic labeling and mass spectrometry, we measured site-specific glycoproteomic turnover across 12 human cancer cell lines and 15 mouse tissues. The resource integrates 125,000 half-life measurements with matched parent-protein data. We found that intact glycopeptide lifetimes increased from Man9 to Man5, a kinetic signature of mannose trimming. A substantial fraction of high-mannose glycoforms were as long-lived as their parent proteins, with local structural shielding supporting glycan retention. *In vivo*, lifetimes varied more between glycan states at one site than between sites carrying the same glycan composition. Turnover profiling systematically identified glycosites potentially stabilizing proteins and pinpointed PD-L1 N200, whose disruption destabilized PD-L1 in colorectal cancer cells. Our interactive GlycoPPT atlas provides the first glycoproteome-wide comparison of glycoform and parent-protein lifetimes across cells and tissues, revealing a dimension of lifetime heterogeneity for glycoproteomics.

## INTRODUCTION

N-glycosylation is a protein modification that plays a crucial role in protein folding, stability, and trafficking^1–3^, as well as in biological processes ranging from development to immune responses and in diseases such as cancer and neurodegenerative disorders^4–7^. Whereas phosphorylation and many other post-translational modifications (PTMs) add a chemically defined group to a protein^8^, mammalian glycoproteins generally do not receive their N-glycans in their final form. During glycoprotein maturation, differences in glycan transfer in the endoplasmic reticulum (ER) give rise to variation in site occupancy (*macroheterogeneity*), whereas subsequent trimming and extension reactions in the ER and the Golgi apparatus generate distinct glycoforms at the same occupied site (*microheterogeneity*)^1,2,9,10^. Thus, at a given sampling time, a single N-glycosylation site can carry structurally distinct glycans on different copies of the same protein. For a given protein in the glycoproteome, *however, how long each glycan state persists in cells and organisms remains largely unknown*.

The lifetime measurement of individual glycan states can provide novel insights for both *basic research* and *translational applications*. *A high-mannose glycoform abundant at a given site could indicate that many newly synthesized proteins continually pass through that short-lived state or that most mature proteins retain the glycan at that site.* Abundance measurements alone cannot distinguish these possibilities. Previous kinetic studies have laid the groundwork for modelling glycoprotein dynamics by focusing on individual proteins^11,12^. Interestingly, these studies found that the glycan processing rates depend on the enzymes and substrates available in each ER and Golgi compartment^13^, the time the protein spends there^11^, and the local accessibility of each glycan within the folded protein^14,15^, essentially highlighting the need for large-scale protein-specific turnover measurements across varied biological context. Such datasets would allow us to address *fundamental questions in glycobiology* that remain largely unresolved, such as where glycoform turnover diverges from that of the parent protein. How do glycoforms at the same site differ in turnover, and which behave as transient states and which persist? To what extent does N-glycan processing at a given site follow conserved trajectories across cell types and tissues?

Distinct N-glycosylation patterns were demonstrated to be associated with human tumor subtypes and Alzheimer’s disease^16–19^. In high-grade serous ovarian carcinoma, for example, high-mannose glycopeptides were enriched in the immunoreactive and proliferative subtypes^20^. Turnover measurements might uncover the abnormal processing steps contributing to the enrichment. In non-small cell lung cancer cells, inhibition of N-glycosylation with NGI-1 impaired EGFR trafficking to the cell surface and sensitized resistant cells to EGFR tyrosine kinase inhibitors^21^. In breast cancer cells, simultaneous mutation of three N-glycosylation sites on the immune checkpoint ligand PD-L1 (N192, N200, and N219) greatly shortened its half-life to approximately 4 h, whereas mutation of N35 alone had little effect^22^. Glycosylation of its receptor, PD-1, has also informed therapeutic antibody development: the monoclonal antibody STM418 preferentially recognizes the long-lived PD-1 glycosylated at N58, blocks its interaction with PD-L1, and enhances antitumor immunity^23^. Thus, site-specific glycosylation can be used to modulate the stability of disease-relevant proteins or therapeutic targets^24^. Resources of such glycosylation sites supporting potential *translational applications* would be desirable.

Recent advances in mass spectrometry (MS) and computational tools^25–29^ have made it possible to identify both the site of N-glycosylation and the composition of the attached glycan from an intact glycopeptide (IGP), enabling large-scale mapping of steady-state N-glycoproteomes across cells and tissues^18,30,31^. Both spectral counting and MS1 precursor intensities have been used for relative label-free quantification of IGPs^32,33^. Recently, we and others have combined pulsed stable isotope labeling by amino acids in cell culture (pSILAC) with MS to quantify the turnover of proteins and of peptides bearing modifications such as phosphorylation, acetylation, ubiquitination and O-GlcNAcylation^34–39^. A recent study in HEK293T cells reported apparent half-lives for five metabolically labeled sialylated N-glycoforms on three cell-surface proteins^40^. Yet datasets that systematically compare the turnover of site-specific N-glycoforms with that of their parent proteins across cells and tissues are still lacking. One major limitation is that computational tools for IGP quantification have lagged behind those for identification^33^. These tools have not been fully evaluated across biological contexts and diverse samples, whereas robust tracking of the newly labeled fraction of individual glycoforms over time presents an additional challenge.

In this study, we combined pSILAC with intact glycopeptide mass spectrometry and developed pGlycompare, a new algorithm for reliably measuring N-glycoproteome turnover. Our atlas spans 12 human cancer cell lines and 15 mouse sample types, comprising approximately 125,000 half-life measurements of site-specific N-glycoforms. Comparisons with parent proteins and deglycosylated peptides revealed how glycan processing and protein renewal jointly shape glycoproteomic turnover. Notably, we found about 40% of the high-mannose sites as long-lived as their parent proteins, supporting their retention on mature protein copies, which label-free quantification alone cannot reveal. Meanwhile, turnover profiling prioritized hundreds of candidate stabilizing glycosites and pinpointed PD-L1 N200, whose disruption destabilized PD-L1 in RKO cells. Furthermore, our lifetime data provide a comprehensive dissection of biological variability raised by glycosylation macroheterogeneity and microheterogeneity in different tissues and brain regions. The resulting resource on <u>glyco</u>sylated <u>p</u>rotein and <u>p</u>eptide turnover, GlycoPPT, is accessible via an interactive web portal (https://yslproteomics.shinyapps.io/GlycoPPT/).

## RESULTS

### Establishing a high-quality N-glycoproteomic turnover landscape at site-specific glycan resolution across cells, mouse tissues and brain regions

To systematically profile N-glycoproteomic turnover kinetics at the site-specific glycan level, we combined *in vitro* and *in vivo* pSILAC labeling^41,42^, intact glycopeptide (IGP) enrichment^29,43^, IGP quantification with pGlycompare, a new computational toolkit we developed together with this work (see below), and ODE-based modeling with JUMPt to estimate apparent half-lives (T₅₀)^44^ (**Figure 1** and **Methods**). For the *in vitro* atlas, we profiled 12 human cell lines representing cervical cancer (three HeLa strains^45^: HeLa5 [CCL2.2], HeLa7 [CCL2], and HeLa8 [Kyoto]), melanoma (RPMI-7951, A375, and SH-4), colorectal cancer (RKO, SNU61, and SW48), and breast cancer (MCF-7, SK-BR-3, and T-47D). Cells were labeled with Lys8/Arg10 and harvested at 0, 1, 4, and 12 h. For the *in vivo* atlas, we analyzed six peripheral tissues (heart, liver, spleen, lung, kidney, and gut), eight brain regions, and plasma from mice fed a Lys6 diet. The tissue samples were collected on 0, 8, or 32 days of labeling (see **Methods** for details). *A key feature of this design was the matched parent-protein reference.* In cells, total-proteome analysis of the same digests yielded half-lives for an average of 7,714 proteins per cell line. In mice, we analyzed aliquots of the same tissue homogenates used in our previous proteome and phosphoproteome turnover atlas, which covered more than 11,000 proteins (Li et al., 2025 ^36^). This design allowed glycoforms and their parent proteins to be strictly compared in the same cells and animals over the same labeling time course (**Figure 1A–D**). Overall, our half-life measurements covered 37,380 site-specific N-glycoforms (20,210 in cell lines and 17,170 in mouse samples), and abundance quantification covered 73,141 (35,328 in cell lines and 37,813 in mouse samples). On average, we measured 5,175 glycoform half-lives per cell line and 4,350 per mouse tissue (excluding plasma), with an average of 5,114 per brain region (**Figure 1D**). The depth of abundance analysis in mouse samples was comparable to that of previous large-scale label-free studies^18,30,31^; however, our turnover datasets are essentially unprecedented.

**Figure 1.**
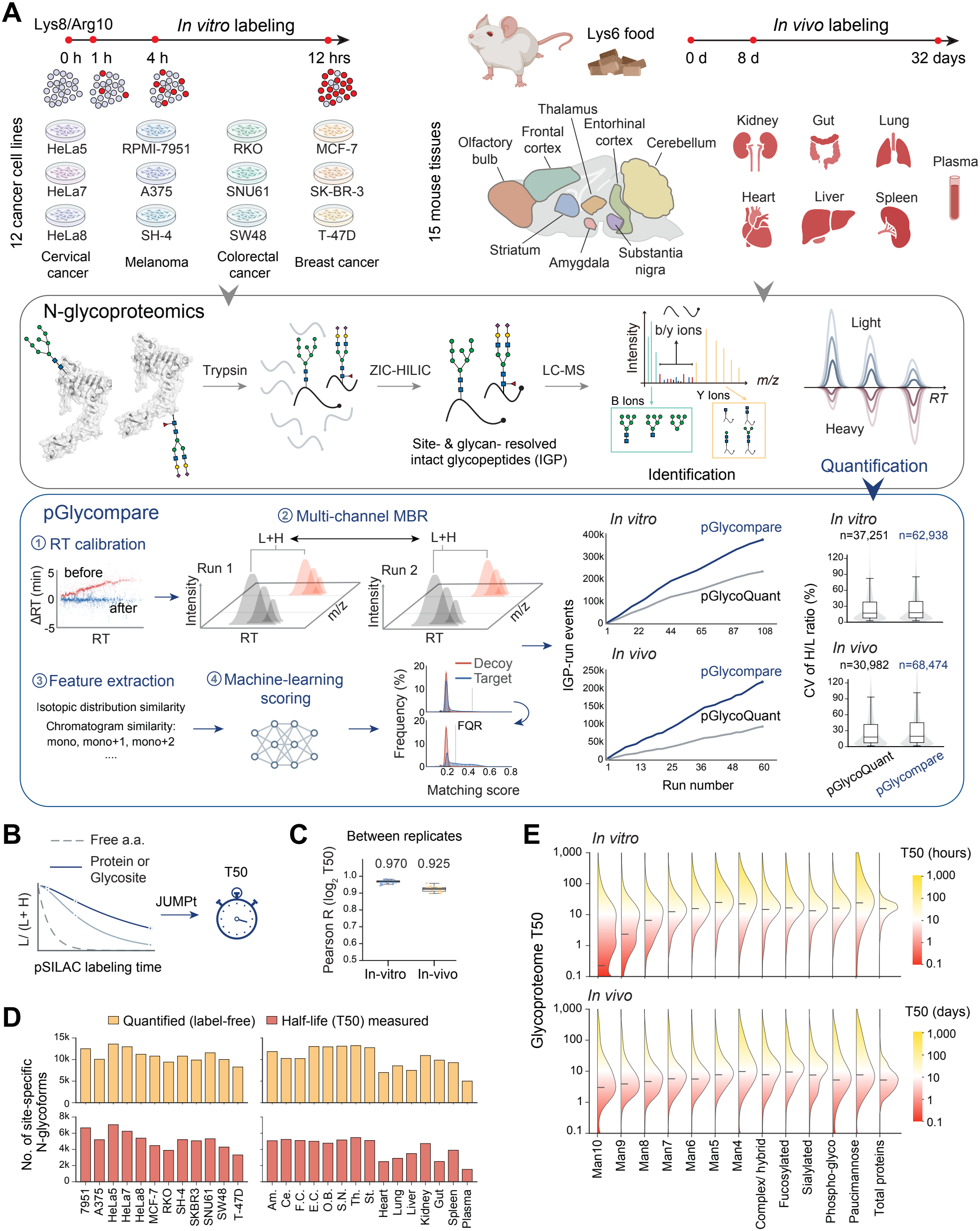
Site-specific N-glycoform turnover in human cancer cell lines and mice. (A) Pulse SILAC workflow for intact N-glycopeptides (IGPs) from 12 human cancer cell lines and 15 mouse sample types, with pGlycompare quantification. Curves and boxplots compare heavy-to-light (H/L) ratio events used for half-life estimation and replicate coefficients of variation (CVs) with pGlycoQuant. Plasma was collected on days 0, 8, and 16. (B) JUMPt based estimation of apparent half-life (T_50_) from the light fraction, L/(L + H), corrected for free amino acid labeling. (C) Pearson correlations of log_2_ T_50_ between biological replicates. Numbers indicate medians. (D) Number of site-specific glycoforms (unique gene–site–glycan combinations, see Methods) with label-free abundance (top) or half-life (bottom) measurements in each sample type. Am., amygdala; Ce., cerebellum; F.C., frontal cortex; E.C., entorhinal cortex; O.B., olfactory bulb; S.N., substantia nigra; Th., thalamus; St., striatum. (E) T_50_ distributions by glycan class in cells (hours) and mouse samples (days), with total proteins as reference. Lines mark medians calculated from all values.

Measuring glycoproteomic abundance and lifetime across biological contexts requires robust IGP quantification and precise determination of SILAC Heavy-to-light (H/L) ratios. We therefore built pGlycompare on pGlycoQuant^33^ to quantify IGPs in data-dependent acquisition (DDA) MS data using MS1 isotope chromatograms (hereafter referred to as “evidence”) from both H and L channels (**Figures 1A and S1A**). ***First,*** using high-confidence identifications from pGlyco3^25^ or MSFragger-Glyco^27^, pGlycompare calibrates retention times (RTs) across runs^46^ and reconstructs evidences for the H and L forms of each IGP (**Methods**). It then uses evidences from both channels for match-between-runs (MBR)^33^, scoring candidate evidences by machine learning model based on isotopic and chromatographic similarity and other features (**Figure S1B–C**). A target–decoy strategy controls the false quantitation rate (FQR) below 1% for the glycopeptide-spectrum matches (GPSMs) (**Figure 1A**). Across mouse brain regions, RT calibration increased the fraction of target IGP matches passing the 1% FQR threshold for the GPSMs from 2.42% to 47.25%. ***Second,*** IGPs are generally larger than unmodified peptides. Therefore, early in SILAC labeling, the broad isotope envelope of an abundant light IGP can obscure the much weaker heavy signal. Thus, before calculating the H/L ratio, pGlycompare uses the theoretical isotope distribution^47,48^ to subtract the light-channel contribution from the heavy signal (**Figure S1D**). The resulting ratios were highly concordant between the two identification engines (Pearson *r* = 0.975 in mouse samples and 0.982 in cells; **Figure S1E**). Overall, pGlycompare yielded 69% more H/L ratios usable for half-life estimation *in vitro* and 121% more *in vivo* than pGlycoQuant while maintaining comparable replicate CVs (**Figure 1A**; **Figure S1F**).

Label-free glycopeptide abundance profiles generated with pGlycompare correlated more strongly between biological replicates than between distinct cell lines or tissues: median Pearson correlations for log₂ intensity were 0.93 within versus 0.66 between cell lines and 0.89 within versus 0.48 between mouse sample types (**Figure S1G–H**). In cells, the median replicate CV for label-free intensity was 25.6% with pGlycompare, compared with 45.8% with pGlycoQuant (**Figure S1I**). Notably, this reproducibility extended to site-specific glycoform lifetimes: median replicate correlations for log₂ T₅₀ reached 0.970 in cell lines and 0.925 in mouse samples (**Figure 1C**), providing a robust basis for profiling IGP lifetimes.

Across all site-specific N-glycoform measurements, the median half-life was 12.3 h in cultured cells and 7.5 days in mouse samples (**Figure 1E**). In cells, median T₅₀ values for complex/hybrid, fucosylated, and sialylated glycoforms clustered near the total-proteome median (13.4–16.6 h versus 15.7 h). High-mannose glycoforms, by contrast, showed a striking kinetic gradient: median T₅₀ increased progressively from Man9 (2.3 h) through Man8, Man7, and Man6 to Man5 (24.7 h). Intriguingly, the ordering of glycoform lifetimes recapitulated the sequence of mannose trimming and N-glycan processing^10^. The increase from Man9 to Man5 was attenuated but still significant in vivo, with median T₅₀ nearly doubling from 3.9 to 7.7 days (paired sign test, P = 2.5 × 10⁻⁶).

In summary, nearly 125,000 high-quality measurements of site-specific N-glycoform lifetimes provide a comprehensive glycoproteome-wide view of how apparent lifetimes vary across glycan states both *in vitro* and *in vivo*. With its matched parent-protein measurements, this *Resource* allowed us, for the first time, to examine how glycan processing and protein renewal jointly contribute to glycoform turnover.

### Comparing glycopeptide turnover in vitro and in vivo reveals a kinetic signature of stepwise N-glycan processing

Given the high dependency of glycoform T₅₀ on glycan states, we first checked how well the relative T₅₀ profiles captured biological differences between samples. Among the 12 cell lines, we found that HeLa5 and HeLa7, the two close sub-strains, showed the most similar IGP abundance and turnover profiles, as expected (Pearson *r* = 0.90 and *r* = 0.88, respectively; **Figure 2A-B**, and PCA results in **Figure S2A-B**). The Kyoto HeLa strain (HeLa8) differed from HeLa5 and HeLa7 to an extent comparable to that observed between distinct cell lines, consistent with our previous report^45^. In mice, both abundance and T₅₀ measures captured the similarity among the eight brain regions (mean *r* = 0.87 for abundance and 0.82 for T₅₀). Between brain regions and peripheral organs, however, the mean correlation fell to 0.48 for abundance and 0.22 for T₅₀ (**Figures 2C–D** and **Figure S2C-D**). Median between-sample correlations were lower for T₅₀ than for abundance in all major glycan classes except high-mannose glycoforms in cell lines (**Figures S2E–H**). Together, glycopeptide lifetimes reflected biological variation among samples as well as, if not better than, glycopeptide abundance did.

**Figure 2.**
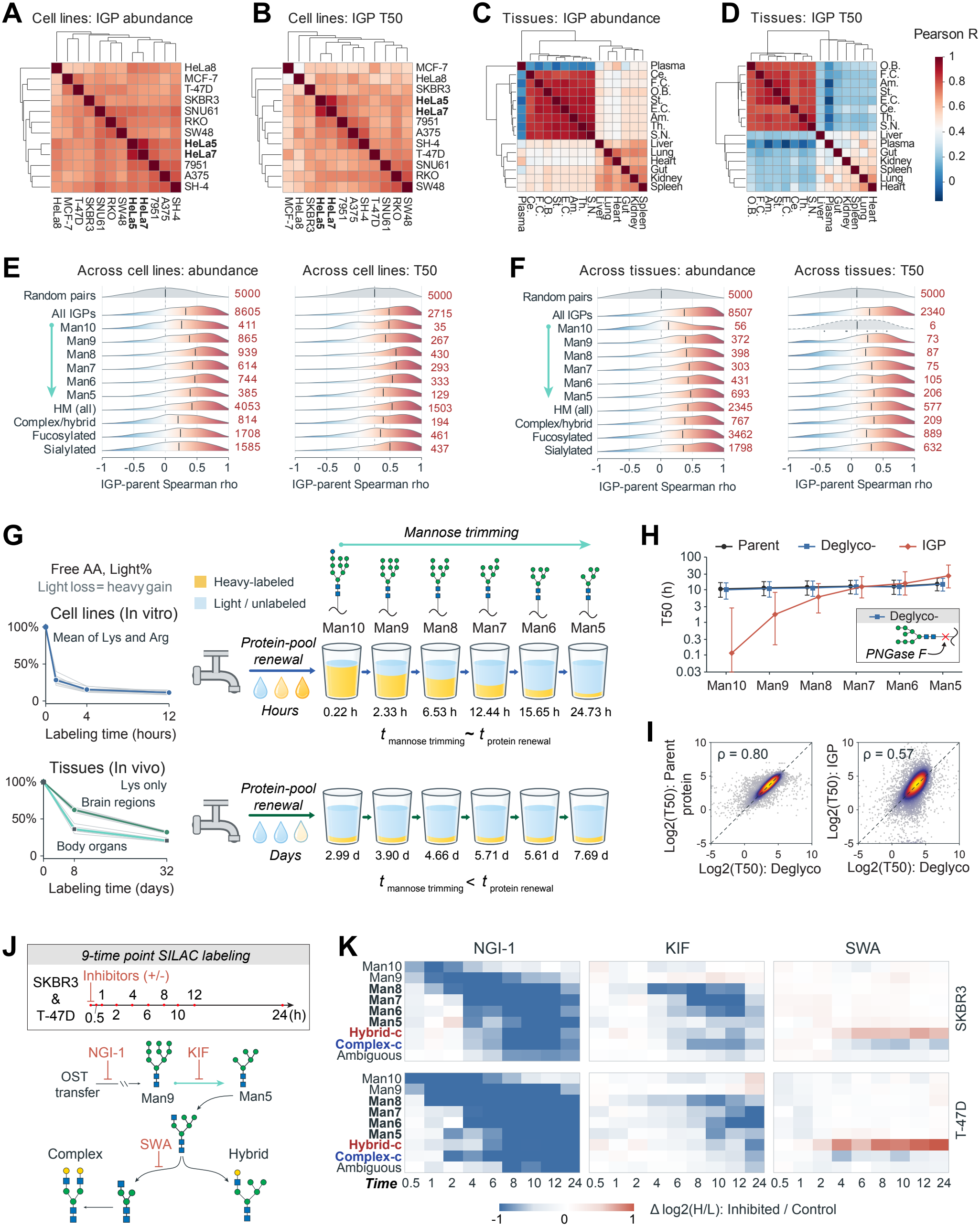
Glycopeptide turnover reflects protein renewal and glycan processing. (A–D) Hierarchical clustering of 12 cell lines (A and B) and 15 mouse sample types (C and D) by Pearson correlation of intact glycopeptide (IGP) log_2_ abundance (A and C) or log_2_ apparent half-life (T_50_, B and D). Brain-region abbreviations as in Figure 1D. (E and F) Spearman correlations between IGPs and their parent proteins across cell lines (E) and mouse samples (F) for abundance (left) and T_50_ (right). Random pairs, 5,000 IGPs paired with non-parent proteins. Ticks mark medians, dashed lines the random-pair median, and numbers the pair counts. Tissue T_50_ correlations exclude plasma. (G) Curves show unlabeled free amino acid fractions (mean ± SEM) in cells (Lys and Arg averaged) and tissues (Lys only). The model shows mannose trimming relative to protein renewal, with median IGP T_50_ below each pool. Herein, Man10 denotes Glc₁Man₉GlcNAc₂. (H) Median T_50_ and interquartile ranges for matched IGPs, PNGase F-deglycosylated peptides, and parent proteins in cells, grouped by the glycan composition of the matched IGP. (I) Deglycosylated peptide log_2_ T_50_ versus parent-protein (left) or IGP log_2_ T_50_ (right) in 9,539 matched observations. Color indicates point density, dashed lines indicate equality, and ρ denotes Spearman correlation. (J) Pulse SILAC in SK-BR-3 and T-47D cells at nine time points (0.5–24 h) with vehicle, NGI-1 (oligosaccharyltransferase inhibitor), kifunensine (KIF, class I α-mannosidase inhibitor), or swainsonine (SWA, Golgi α-mannosidase II inhibitor). (K) Median inhibitor-minus-control difference in the log_2_ heavy-to-light ratio (H/L) by glycoform class and time. Hybrid-c (hybrid-compatible), Complex-c (complex-compatible) and Ambiguous classes were assigned by non-core Hex and HexNAc counts irrespective of sialylation or fucosylation (see Methods).

To understand the difference in apparent lifetime between early and processed glycan states, we next examined how glycopeptide turnover correlated with parent-protein renewal. Relative to random pairing, matching IGPs to their parent proteins increased the median Spearman ρ more for abundance than for T₅₀ in both cells (0.32 versus 0.23) and tissues (0.36 versus 0.20; **Figures 2E–F**). High-mannose IGPs tracked parent-protein abundance most closely in both systems. For T₅₀, however, the strongest correlations were observed for high-mannose IGPs in cells and complex/hybrid IGPs in tissues. Within every glycan class, correlations between individual IGPs and their parent proteins varied widely. Thus, glycoform abundance and turnover cannot be reliably inferred from parent-protein measurements alone.

The clearest contrast between cells and tissues emerged along the high-mannose series: median T₅₀ increased approximately 110-fold from Man10 (Hex₁₀HexNAc₂) to Man5 in cultured cells, compared with 2.6-fold in mouse tissues (**Figure 2G**). We first examined how rapidly heavy amino acids became available for protein synthesis. The fraction of free lysine and arginine that remained unlabeled, estimated by mass spectrometry from missed-cleavage peptides^36,44^, fell to 28% within 1 h in cultured cells. After 8 days of dietary labeling in mice, the corresponding fraction was 36% in peripheral organs and 62% in brain regions. Our T₅₀ estimates accounted for these differences in precursor labeling^44^. We therefore hypothesized that sequential mannose trimming delays the appearance of newly synthesized proteins in the Man5 pool relative to the Man9 pool. Under this model, the shallower T₅₀ gradient in tissues would reflect a smaller fraction of the parent protein’s lifetime spent in mannose trimming than in cultured cells.

To test this model, we first treated IGPs with PNGase F^49^ after cell harvest to remove their N-glycans, allowing us to measure turnover *at the same sites* independently of glycan state (**Figure S2I**). In the matched set, median T₅₀ rose sharply from Man10 to Man5 for IGPs but only modestly for the corresponding deglycosylated peptides and parent proteins (**Figure 2H**). Man6 and Man5 had longer median T₅₀ values than their matched deglycosylated peptides and some processed glycoforms (**Figures 1E and 2H**), possibly reflecting limited exposure to protein degradation machinery during Golgi transit. Across 9,539 matched observations, deglycosylated peptide T₅₀ correlated more closely with parent-protein T₅₀ than with IGP T₅₀ (Spearman ρ = 0.80 versus 0.57; **Figure 2I**). These results suggest that the pronounced gradient among IGPs was largely absent from their backbones, supporting a contribution from sequential glycan processing.

We further perturbed N-glycan transfer and processing by treating SK-BR-3 and T-47D cells with one of three inhibitors during pulse labeling for 0.5–24 h (**Figure 2J**). H/L ratios were highly reproducible across biological replicates (median Pearson r = 0.92; **Figure S2J**). NGI-1 inhibited oligosaccharyltransferase-mediated glycan transfer^50^ and broadly reduced H/L ratios across glycoform classes. Kifunensine (KIF), which blocks class I α-mannosidases^51^, increased Man9 H/L at selected time points but reduced H/L for Man8–Man5 and downstream processed forms. Swainsonine (SWA), which inhibits Golgi α-mannosidase II^52^, increased H/L for hybrid-compatible glycoforms and reduced it for complex-compatible forms, with little effect on upstream high-mannose states (**Figure 2K**). These patterns persisted after normalization to parent-protein labeling (**Figure S2K**).

Collectively, these results identify the high-mannose T₅₀ gradient, more pronounced *in vitro* than *in vivo*, as a kinetic signature of stepwise N-glycan processing.

### Glycofan integrates glycoform abundance and lifetime from individual glycosites to whole glycoproteomes

Protein turnover captures a functional dimension that is largely independent of protein expression^53,54^. In protein N-glycosylation, the concepts of *macroheterogeneity* and *microheterogeneity* so far have been used to describe variation in site occupancy and glycan composition. By contrast, the *lifetime heterogeneity* of protein N-glycoforms remains largely uncharacterized. For example, in our CD44 data, sialylated glycoforms accounted for similar fractions of the glycopeptide signal in SK-BR-3 and T-47D cells (44.5% and 46.1%, respectively), yet their median T₅₀ differed markedly by more than 20-fold (52.4 versus 2.4 h). Parent-protein T₅₀ was similar in the two cell lines (12.9 versus 11.6 h). This lifetime heterogeneity likely reflects differences in the cell-surface retention of sialylated CD44 glycoforms, a distinction potentially important in cancer research^55,56^. To visualize these three properties simultaneously, we developed ***Glycofan***, a graphical framework that integrates glycan composition, relative abundance and turnover across multiple levels of biological organization (**Figure 3A**). In this six-bladed visualization, total fan area represents log-scaled, riBAQ-calibrated^57,58^ glycopeptide abundance **(see Methods)**. The six blades distinguish early, middle, and late high-mannose forms, as well as complex/hybrid, fucosylated, and sialylated forms. Each blade shows the relative abundance of its class by area and its median apparent T₅₀ by color, from short (red) to long (blue), similar to our previous heat-circle plot^36^. Because calibrated abundances can be summed and class-specific lifetimes recalculated at each level, Glycofan display is able to e.g., extend from a single ERBB2 glycosite to the receptor as a whole, the receptor tyrosine kinase signaling pathway, and ultimately the entire *in vitro* or *in vivo* glycoproteome.

**Figure 3.**
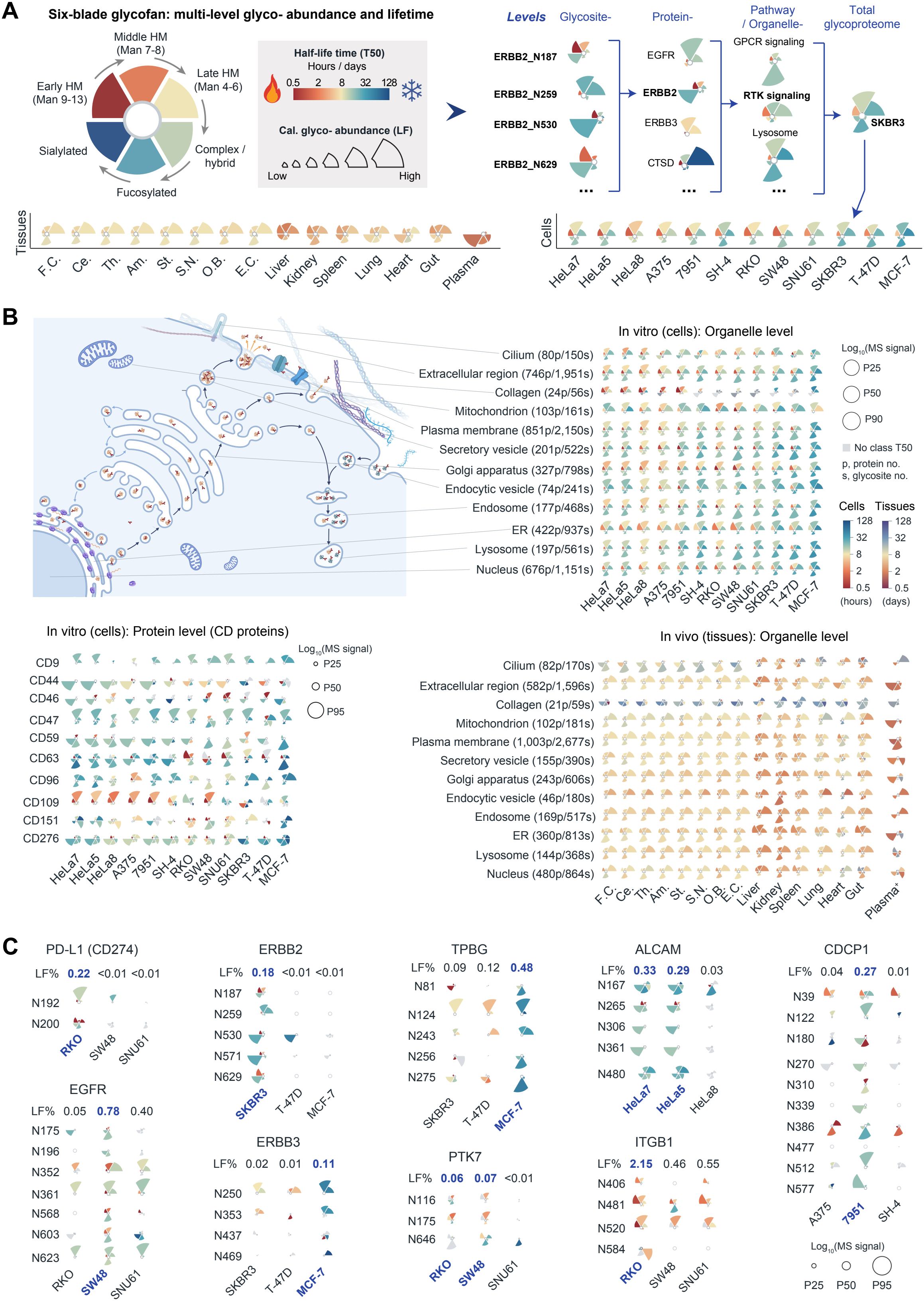
Glycofan visualizes glycopeptide abundance and turnover across biological scales. (A) Glycofans summarize glycosites, proteins, protein sets, and whole glycoproteomes. Fan area reflects log-transformed calibrated glycopeptide abundance. Each blade shows one glycan class as a fraction of the summed abundance of the six displayed classes. Color indicates median apparent half-life (T_50_, hours in cells and days in mouse samples). Gray blades indicate missing T_50_ estimates. Bottom, whole-glycoproteome profiles. (B) Left, schematic of the represented compartments. Right, 12 compartment-associated protein sets across 12 cell lines and 15 mouse sample types. Labels give protein (p) and candidate glycosite (s) counts. For plasma (^+^), fan area is approximate (see Methods). Lower left, 10 CD proteins across the same cell lines. (C) Site-specific glycofans for nine membrane proteins, each shown in three cell lines from the same cancer type. LF% is the percentage of total glycopeptide signal in each cell line contributed by the indicated protein. Blue labels highlight cell lines with higher LF%.

The multilevel Glycofan plots provide biological insights at the glycosite, glycoprotein, and glycoproteome levels (**Figures 3A–C and S3**). ***At the scale of whole glycoproteomes,*** middle high-mannose forms contributed the most signal in all 12 cancer cell lines, whereas early high-mannose forms had the shortest T₅₀ (**Figure 3A**). All eight brain regions shared a different profile: late high-mannose forms alone accounted for 47.2%–53.9% of the signal, as previously reported^59^. The plasma glycoproteome was enriched in processed glycoforms, as expected; and our plasma data further suggest that sialylated forms alone account for 64.2% of the signal.

***At the level of organelles,*** the share of high-mannose forms decreased progressively across proteins annotated to the ER, Golgi, and plasma membrane in cultured cells, while the fucosylated forms increased, consistent with N-glycan processing along the secretory pathway^10^ (**Figure 3B**). In all eight brain regions, cilium-associated proteins stood out against the high-mannose-dominated background: fucosylated forms alone accounted for 53.5%–63.9% of their glycopeptide signal. In the kidney, fucosylated forms accounted for a larger share of the signal on endocytic vesicle proteins than in the kidney glycoproteome as a whole (55.1% versus 23.8%), yet their median apparent T₅₀ was shorter (1.6 versus 4.3 days). These patterns indicate that spatial fucosylation may be utilized to support tissue-specific functions, such as cilium formation in the brain and receptor-mediated uptake in the kidney^60,61^. Collagens showed a strikingly consistent pattern across all 14 solid tissues: the median apparent T₅₀ of sialylated glycoforms in the collagen trimer set was 2.0–11.4 times that of the whole-tissue levels, possibly due to the structural supporting role of collagens across tissues.

***At the level of protein classes,*** for example, Glycofan revealed complementary patterns among CD proteins profiled across 12 cell lines (**Figure 3B**). In HeLa7, middle high-mannose forms accounted for similar fractions of the CD47 and CD109 glycopeptide signals (74.1% and 72.6%), yet their median T₅₀ was more than sixfold longer on CD47 (18.1 versus 2.8 h). These glycoforms were longer-lived on CD47 than on CD109 in nine of ten evaluable cell lines. CD59 illustrated the converse: sialylated forms accounted for 78.4% of its glycopeptide signal in RKO but only 2.3% in SNU61 cells, despite similar median T₅₀ values (17.1 and 19.1 h, respectively). Thus, glycoform abundance and stability may together contribute to the diverse roles of CD proteins in cell adhesion and immune regulation^62^.

***At the level of individual proteins,*** as examples shown in **Figure 3C**, membrane glycoproteins highly expressed in specific cell lines within a cancer type tended to show greater glycoform diversity and longer glycoform half-lives in those lines. Among breast cancer cell lines, ERBB2 accounted for 0.18% of the total glycopeptide signal (LF%) in SK-BR-3 but less than 0.01% in both T-47D and MCF-7 ^63^. At N530 alone, we detected 28 glycan compositions in SK-BR-3 versus three in each of the other two lines. Among melanoma cell lines, CDCP1 glycoforms had a longer median T₅₀ in RPMI-7951 (14.2 h) than in A375 (2.6 h) or SH-4 (3.9 h). Even within RPMI-7951, the T₅₀ of Man9 on CDCP1 varied by site: 2.3 h at N39 versus 17.1 h at N577. Together with the CD44 example above, these profiles highlight not only membrane protein targets but also their specific glycosite and glycoform as potential targets in a given cancer context^64,65^.

To facilitate the navigation of our entire data basis, we developed GlycoPPT, a user-friendly web atlas (**Figure S3**). GlycoPPT generates Glycofan plots for glycoproteins and functional protein sets of interest. The atlas also maps glycosites onto experimental and predicted 3D protein structures, annotates lifetimes of individual glycoforms along the N-glycan processing pathway, and visualizes how glycosylation inhibitors temporally alter glycoform labeling. Taken together, Glycofan plots and the GlycoPPT atlas reveal glycoform *lifetime heterogeneity* as a distinct dimension that complements the concepts of microheterogeneity and macroheterogeneity.

### High-mannose glycans at a substantial fraction of sites do not complete processing before protein maturation

Upregulation of glycoforms bearing high-mannose N-glycans (Man₅–₉GlcNAc₂) has been reported in several human cancers^20,66^. Given the overall stepwise increase in T₅₀ from Man9 to Man5 described above, we asked whether high-mannose enrichment always reflects enhanced synthesis of proteins passing through these trimming steps or whether, at some sites, it instead reflects increased abundance of mature parent proteins that retain high-mannose glycans. We reasoned that our lifetime measurements could distinguish these possibilities. To identify sites of potential retention, we required that (a) at least one Man5–Man9 glycoform have an apparent T₅₀ comparable to or longer than that of its backbone reference and that (b) processed glycoforms account for less than 8% of the site’s glycopeptide signal in the same cell line (see **Methods**). We used the deglycosylated peptide from the same site as the reference when available and the parent protein otherwise (**Figure 4A**). Across the 12 cell lines, we identified 1,110 *persistent high-mannose sites* (persistent HM) on 637 proteins. More than 40% of the high-mannose sites included in the structural comparison met these criteria. And retention was not confined to a single trimming stage: at 727 sites, more than one Man5–Man9 composition met the lifetime criterion across the cell lines surveyed, suggesting that N-glycan processing can effectively stall at any stage of mannose trimming (**Figures S4A–B**).

**Figure 4.**
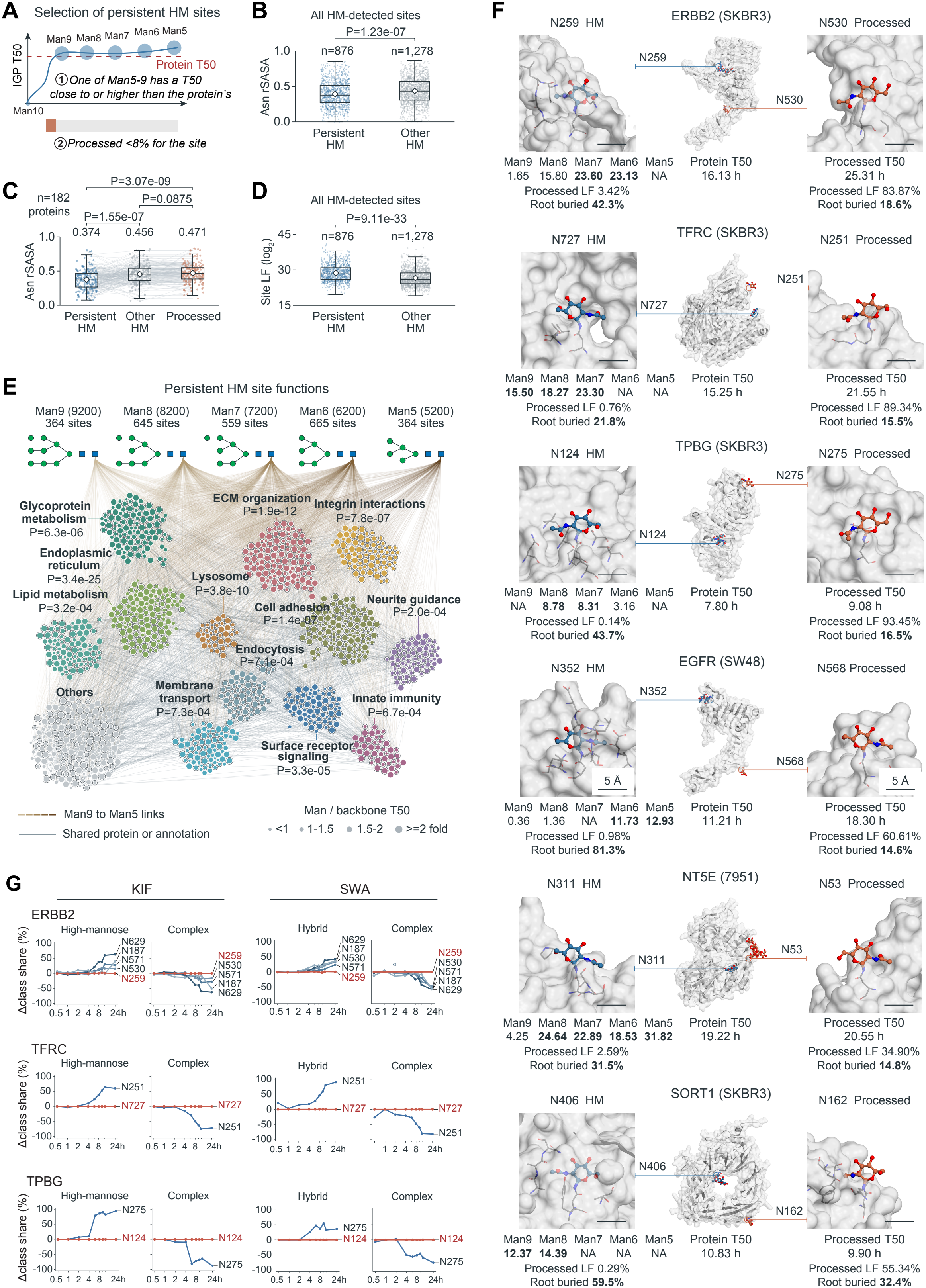
Structural features and inhibitor responses of persistent high-mannose sites. (A) Persistent high-mannose (HM) sites had at least one Man5–Man9 glycoform with a T₅₀ near or above the backbone T₅₀ and <8% of site-specific label-free (LF) intensity from processed glycoforms in the same cell line. (B) Asn relative solvent-accessible surface area (rSASA) in AlphaFold models at persistent and other HM sites. (C) Mean Asn rSASA by site class within 182 proteins. Each point represents the mean Asn rSASA across sites of the same class within a protein. Lines connect the three class means for each protein, and numbers indicate group means (two-sided Wilcoxon signed-rank tests). (D) Total site abundance (log_2_ LF) for the same sites as in (B), summarized by the median across cell lines with detectable HM at each site. P values in B and D are from two-sided t tests with standard errors clustered by protein. (E) Functional network of 1,110 persistent HM sites. Node size indicates the HM-to-backbone T_50_ ratio. Rings indicate another site on the same protein with ≥20% processed LF in the same cell line (Enrichment *P* values, one-sided Fisher’s exact tests). (F) Glycan roots at paired persistent HM (blue) and processed (orange) sites in six PDB structure examples. Root burial is the fraction of the first GlcNAc surface buried by the same chain, excluding the attached Asn. Bold T_50_ values mark qualifying Man glycoforms. NA, not quantified. Scale bars, 5 Å. (G) Changes in glycoform class shares in SK-BR-3 cells treated with kifunensine or swainsonine. Class share (%) was calculated as the summed light + heavy signal of a given glycoform class (high-mannose, hybrid, or complex) divided by the total light + heavy signal of all glycoforms. Red marks persistent HM sites.

To discern how persistent HM sites relate to protein folding and local structure, we mapped these sites in AlphaFold models to compare the relative solvent-accessible surface area (rSASA) of the glycosylated Asn at persistent and other HM sites. Indeed, persistent HM sites were less solvent-accessible than other HM sites (P=1.23e-07, **Figure 4B**). Within the same proteins, this difference remained, whereas rSASA did not differ significantly between other HM sites and processed sites (P=0.0875, **Figure 4C**). Consistent with the accumulation of persistent glycoforms, total glycopeptide abundance was substantially higher at persistent HM sites than at other HM sites (P=9.11e-33, **Figure 4D**). Experimental structures in the Protein Data Bank (PDB) further confirmed the difference in Asn accessibility (**Figure S4C-D**) and showed directly that the attached glycan root was more deeply buried at persistent HM sites (**Figure S4E**). These persistent sites also lay closer to disulfide bonds (**Figure S4F**). Moreover, proteins bearing persistent HM sites were enriched for a wide range of glycoprotein functions, including the ER, lysosome, extracellular matrix, cell adhesion and receptor signaling (P<0.001, **Figure 4E**). Among cell-surface receptor signaling proteins alone, 66 carried 117 persistent HM sites, each paired with a processed site on the same protein in the same cell line (**Figure S4G**). PDB structures of ERBB2, TFRC, TPBG, SORT1, EGFR, and NT5E illustrate this contrast: in each protein, the glycan root was more deeply buried at the persistent HM site than at a processed control site, and processed glycoforms accounted for only 0.14%–3.42% of the signal at the persistent sites (**Figure 4F**). **Figure S4H–K** show more examples. Together, these results associate high-mannose retention with local structural burial across diverse glycoprotein classes.

If local structure shields persistent HM sites from processing enzymes, blocking these enzymes should alter glycoform composition mainly at processed sites, with little effect at persistent HM sites. To validate, we tracked relative glycoform abundance at each site over 0.5–24 h of KIF or SWA treatment. As expected, glycoforms at processed control glycosites on e.g., ERBB2, TFRC, and TPBG redistributed across classes: KIF increased the high-mannose fraction, whereas SWA increased the hybrid-compatible fraction and decreased the complex-compatible fraction. In contrast, glycoform class composition at the persistent HM sites ERBB2 N259, TFRC N727, and TPBG N124 remained nearly unchanged (**Figure 4G**).

In summary, our results provide compelling evidence that high-mannose glycans are not merely transient processing intermediates. At a substantial fraction of sites, they persist as stable glycoforms whose retention is associated with local structural shielding of the glycan root and is largely insensitive to inhibition of processing enzymes. Our measurements provide the first glycoproteome-wide estimate of how frequently high-mannose sites retain this glycan state on mature proteins.

### Glycan state–derived lifetime variation exceeds site-to-site variation in vivo

Comparing biological variation among glycosites on the same protein with variation among glycan states at a single site is appealing albeit difficult because distinct IGPs can yield different MS signals at equal molar abundance in previous abundance measurements. Given the distinct physiological functions of tissues^36,67,68^, we asked how variation among glycan states per site and among sites carrying the same glycan composition per protein compares with variation across tissues for the same site-specific glycoform. Our atlas made this three-way comparison possible for the first time by measuring apparent lifetime variation *on a common scale*. For each protein, we summarized each comparison by the median absolute pairwise difference in log₂ T₅₀ (see **Methods**) and plotted the relative magnitudes of the three biological variabilities in a ternary diagram (**Figure 5A**).

**Figure 5.**
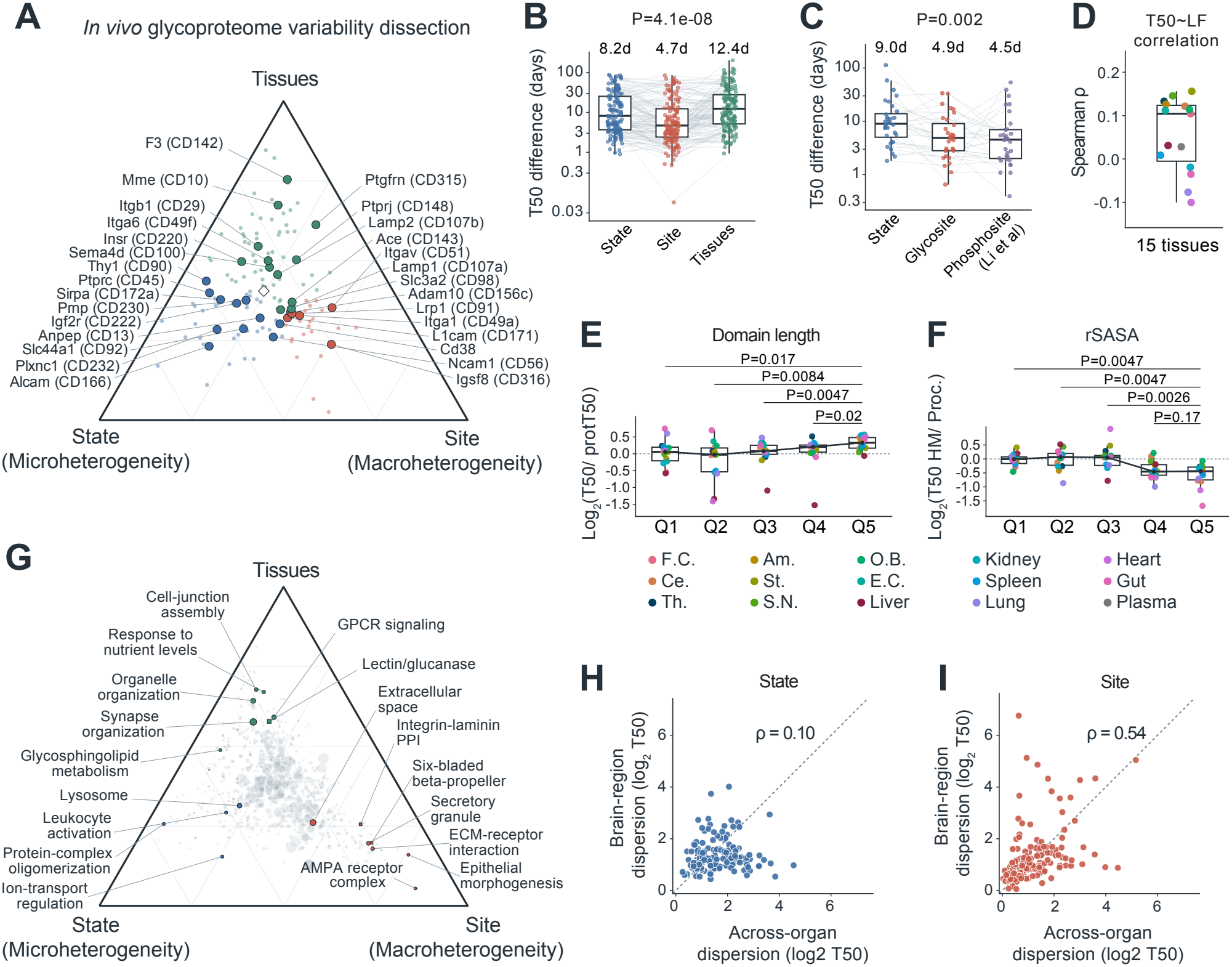
Biological variability dissection of glycoform half-life across glycan states, sites, and tissues. (A) Each circle represents one glycoprotein measured. Within each tissue, *State* compares half-lives of glycoforms at one site and *Site* compares sites carrying the same glycan composition. The Tissues axis compares the same site and glycan composition across tissues. Color marks the largest source of variation. The diamond marks the cohort center. Labels mark CD molecules. (B and C) T_50_ differences in days for the comparisons in A (B) and for glycan states, glycosites, and phosphosites in 45 matched protein–tissue combinations from 32 proteins (C). Lines connect protein summaries and numbers indicate medians (Friedman tests). Phosphosite data are from Li et al.^36^ (D) Spearman correlation between IGP label-free abundance and T_50_ within each of 15 mouse sample types, including plasma. (E and F) Log₂ ratio of glycoform T₅₀ to parent-protein T₅₀ by domain length (E) and within-site differences in median log₂ T₅₀ (high-mannose minus processed) by Asn rSASA in AlphaFold models (F). Each point represents the median across sites within a tissue and quintile. Brackets compare Q5 with each of Q1–Q4 (*P*, two-sided Wilcoxon signed-rank tests). (G) The nearest corner (State, Site, or Tissues) shows which type of half-life variation is most pronounced in each protein set relative to proteins outside that set (see Methods). Circles mark functional sets and squares mark structural or protein-interaction sets. Larger symbols indicate more proteins. (H and I) Within-site glycoform (H) and between-site (I) dispersion for 149 proteins, summarized over six peripheral organs plus brain (x) or eight brain regions (y). Brain values are regional medians. Dashed lines mark equality. ρ, Spearman correlation.

Among the 143 proteins with data for all three comparisons, the median T₅₀ difference between glycan states at a single site was 8.2 days, about 1.75 times the site-to-site difference on the same protein (4.7 days). The largest differences were between organs (12.4 days; Friedman *P* = 4.1 × 10⁻⁸; **Figure 5B**). For proteins also covered by our phosphoproteome turnover atlas^36^, the corresponding differences among glycan states, glycosites, and phosphosites were 9.0, 4.9, and 4.5 days, respectively (Friedman *P* = 0.002; **Figure 5C**). Thus, lifetimes varied more among glycan states per site (i.e., microheterogeneity) than among glycosites or phosphosites on the same protein.

We next sought to identify traits affecting glycoform lifetime variability *in vivo*. ***First,*** we found that glycoform abundance and T₅₀ correlated weakly both within mouse tissues (median Spearman ρ = 0.10; **Figure 5D**) and when individual glycoforms were compared across cell lines or tissues (**Figures S5A–B**). ***Second,*** glycoforms in longer protein domains tended to have longer lifetimes relative to their parent proteins (**Figure 5E**). At the least solvent-accessible sites (bottom quintile, Q1 in **Figure 5F**), high-mannose and processed forms had similar T₅₀ values. At the most exposed sites (top quintile, Q5), high-mannose forms had approximately 26% shorter T₅₀ values than processed forms at the same site. These results agree with the above *in vitro* data, suggesting that limited structural accessibility can stall N-glycan processing. ***Third,*** grouping proteins in the ternary diagram by function revealed a greater relative contribution of organ context for proteins involved in cell-junction assembly or GPCR signaling than for other proteins (*q* < 0.10; **Figure 5G**). Individual glycoforms generally varied less across the eight brain regions than across organs in both abundance and T₅₀ (**Figures S5C–D**; exploratory functional enrichment analysis and comparison^54,69^ in **Figures S5E–F**). ***Fourth,*** proteins with large site-to-site lifetime differences across organs also tended to show large site-to-site differences across brain regions (ρ = 0.54). By contrast, the corresponding correlation for differences among glycan states was weak (ρ = 0.10; **Figures 5H–I**).

In summary, compared with site-to-site variation, lifetime variation among glycan states was not only greater in magnitude but also less consistent across anatomical contexts.

### Specific organ contexts significantly reshape glycoform turnover

Beyond the global comparison of lifetime variability, we examined how specific tissue contexts and function rewire glycoform abundance and turnover. *In the brain*, Man5 and Man6 together accounted for 51.7% of the glycopeptide signal, the highest proportion among the seven organs examined. Whereas Man9 had a median T₅₀ of 4.2 days, median T₅₀ values for Man8–Man5, hybrid, and complex glycoforms ranged from 5.6 to 7.8 days, comparable to the median half-life of the brain proteome^36^ (**Figures 6A–B**). These kinetics indicate that abundant high-mannose glycans can persist on mature brain proteins, consistent with the limited N-glycan complexity of mammalian brain^59^ and evidence that neuronal proteins can reach the cell surface bearing high-mannose glycans without full Golgi processing^70^.

**Figure 6.**
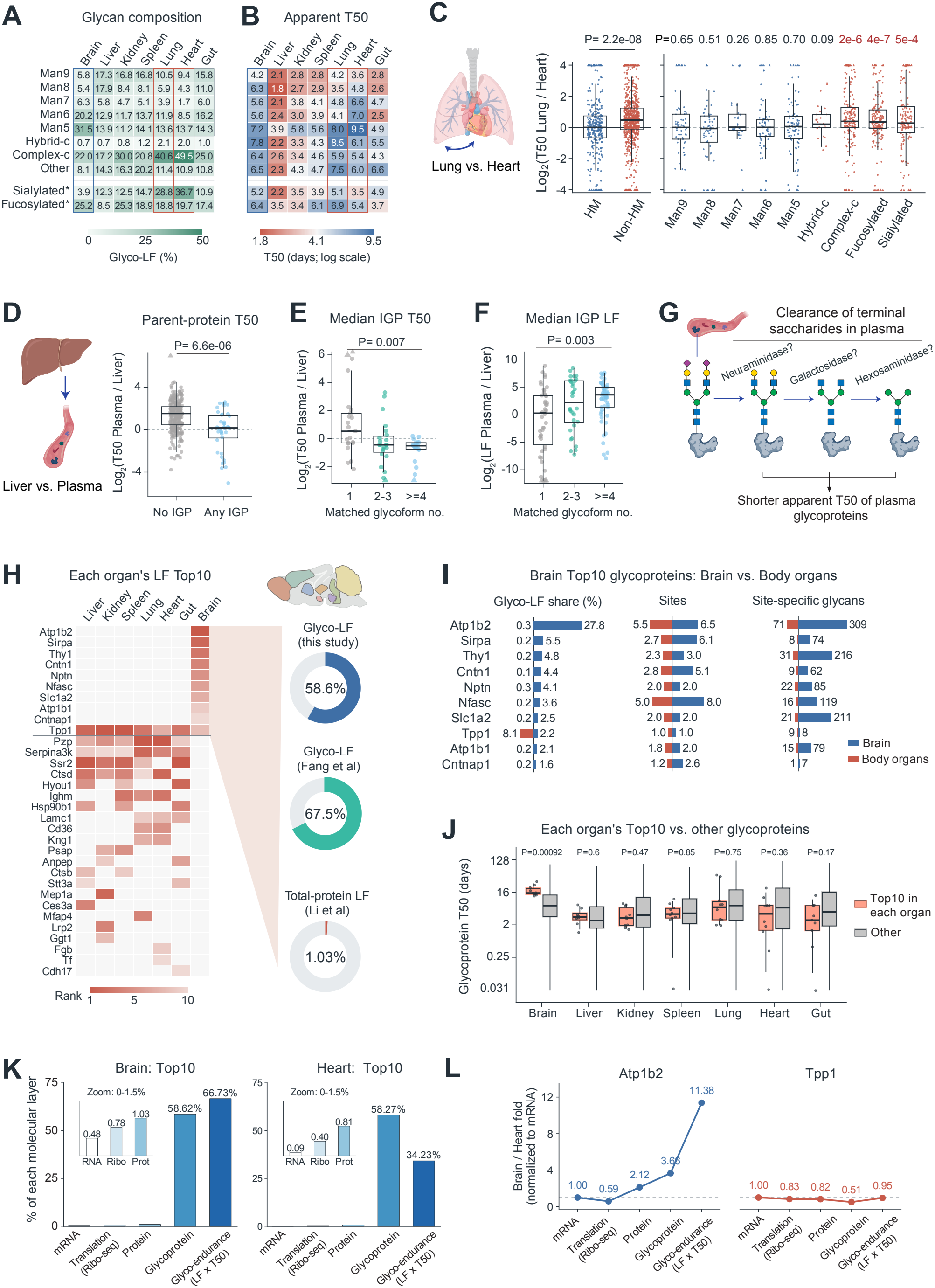
Organ-specific functions reflected by glycoform composition and half-life profiles. (A and B) Share of IGP label-free abundance (A) and median apparent half-life (T_50_, days) (B) by glycan class across seven organs. Brain values summarize eight regions. Hybrid-c and Complex-c denote hybrid- and complex-compatible compositions. Fucosylation and sialylation (asterisks) overlap the composition classes. (C) Lung/heart log_2_ T_50_ ratios for matched IGPs. Left, high-mannose versus other IGPs (two-sided Wilcoxon rank-sum test). Right, points are site medians within each class. Protein medians were tested against zero (two-sided Wilcoxon signed-rank test). (D) Plasma/liver log_2_ ratios of parent-protein T_50_ for proteins with or without IGP detection in plasma or liver (two-sided Wilcoxon rank-sum test). (E and F) Per-protein median plasma/liver log_2_ ratios of IGP T_50_ (E) and abundance (F), grouped by the number of site-specific glycoforms matched in each dataset (Kruskal–Wallis tests). (G) A working model of terminal glycan trimming while the carrier protein persists in plasma. (H) Top 10 glycoproteins in each organ ranked by summed IGP abundance. Rings show the brain Top 10 share of glycopeptide signal in this study and Fang et al.^18^ and of total-protein signal from Li et al.^36^ (I) IGP abundance share, glycosite count, and glycoform count for each brain Top 10 protein. Counts require measured T₅₀ values. Data are averaged across eight brain regions or six peripheral organs. (J) Median IGP T_50_ per protein for each organ’s own Top 10 versus other glycoproteins (two-sided Wilcoxon rank-sum tests). (K and L) Brain and heart Top 10 shares by molecular layer (K) and brain/heart ratios for Atp1b2 and Tpp1 normalized to each gene’s mRNA ratio (L). For each protein, glyco-endurance was calculated by multiplying its summed IGP abundance by the median T_50_ of its IGPs. RNA and ribosome profiling data are from Wang et al.^73^

By contrast, the adjacent *lung and heart* had the highest proportions of complex glycoforms and the most similar IGP abundance profiles among peripheral organs (**Figures 2C–D and 6A–B**). Yet complex, fucosylated, and sialylated glycoforms had longer T₅₀ values in lung than in heart, whereas none of the Man9–Man5 forms differed significantly (**Figure 6C**). At matched sites, relative glycan-class abundances were more concordant between lung and heart than were the corresponding relative lifetimes (Spearman ρ = 0.70–0.83 versus 0.22–0.45; **Figure S6A**). One example is the basement membrane protein laminin γ1: its 22 matched non-high-mannose glycoforms had a median lung/heart T₅₀ ratio of 2.28, and the backbone itself was longer-lived in lung than in heart (55.9 versus 18.1 days). The persistence of mature basement membrane glycoproteins in the lung may help maintain the thin alveolar–capillary barrier required for gas exchange^71^.

We next compared the *liver and plasma* glycoproteomes because the liver secretes many abundant circulating proteins. Does a glycoform persist in circulation as long as the protein that carries it? Although most plasma proteins can turn over more slowly because plasma lacks intracellular degradation machinery^36^, proteins with detected IGPs surprisingly had similar backbone T₅₀ values in plasma and liver (**Figures 6D and S6B**). Across proteins with one, two to three, or at least four glycoforms matched between compartments, the median plasma/liver IGP T₅₀ ratio *even* fell from 1.44 to 0.74 to 0.70 (*P* = 0.007; **Figure 6E**). By contrast, the corresponding plasma/liver abundance signal ratio rose from 1.2 to 4.9 to 12.5 (*P* = 0.003; **Figure 6F**). At first glance, these results seem puzzling, but previous work offers a possible explanation: circulating glycosidases can remove terminal sugars, converting one glycoform into another while the carrier protein remains in circulation^72^. Therefore, a short glycoform T₅₀ may reflect glycan remodeling on an abundant plasma protein rather than the clearance of the protein alone (**Figure 6G**).

To focus on how relative glycoprotein abundance and glycoform lifetime contribute to tissue specialization while minimizing the influence of differences in cell division and overall proteome lifetime, we compared *brain and heart*, both of which rely on long-lived, largely postmitotic cells^36^. Strikingly, just ten proteins (the Top 10) accounted for 58.6% of the brain total IGP signal in our glycoproteome data and 67.5% in an independent brain glycoproteome dataset, yet only 1.03% of the total proteomic data (**Figure 6H**). For all but Tpp1, the higher share of IGP signals in brain than in peripheral organs was accompanied by a much greater increase in the number of detected glycan states than in the number of glycosites (**Figure 6I**). Brain was also the only organ in which the Top 10 had significantly longer glycoform lifetimes than the remaining glycoproteins (median T₅₀, 15.3 versus 6.8 days; *P* = 0.00092; **Figures 6J and S6C**), a difference not explained by the abundance differences of the parent proteins (**Figure S6D**). To determine at which molecular layer brain and heart diverged, we mapped each organ’s Top 10 across published multi-omics across-tissue datasets including ours^36,73^. Each organ’s Top 10 contributed less than 1.1% of the signal at the mRNA, translation, and total-protein levels, but accounted for 58.6% of the glycopeptide signal in brain and 58.3% in heart. Weighting abundance by apparent lifetime (glyco-endurance, LF × T₅₀) raised the brain Top 10’s share to 66.7% but lowered the heart Top 10’s share to 34.2% (**Figure 6K**). Atp1b2, the most abundant brain glycoprotein, alone accounted for 27.8% of the brain glycopeptide signal, with apparent lifetimes shown for 141 glycan compositions at N220 (**Figures 6I and S6E**). Relative to its brain/heart mRNA ratio, Atp1b2 showed less brain enrichment at translation (0.59-fold) but greater enrichment at the total-protein (2.12-fold) and glycopeptide (3.66-fold) levels. Lifetime weighting amplified the glycopeptide contrast a further threefold, to 11.38-fold relative to mRNA, whereas the corresponding ratio for Tpp1 remained close to its transcript reference (**Figure 6L**). Taken together, the combination of high glycoform abundance and disproportionately long lifetimes best revealed how dominant glycoproteins differed across tissues, as exemplified by the brain.

### Turnover profiling prioritizes glycosites potentially regulating protein stability, including PD-L1 N200

One proposed function of N-glycosylation is to stabilize membrane proteins^5^, as demonstrated for the immune checkpoint ligand PD-L1 in breast cancer cells^22,74^. We examined our data of PD-L1 in RKO colorectal cancer cells, where it accounted for the highest share of both total-protein and glycopeptide signal among the 12 cell lines (**Figures S7A–B**). All four known PD-L1 glycosites were detected, but N192 and N200 together accounted for 99.9% of the PD-L1 glycopeptide signal (92.3% and 7.5%, respectively) with little contribution from N219 or N35. In PD-L1 experimental structure, the first core GlcNAc was more deeply buried at N192 than at N200 (48.2% versus 21.6% burial; **Figure 7A**). At N200, all detected high-mannose glycoforms turned over faster than the parent protein, whereas most fucosylated or sialylated forms turned over more slowly (**Figure 7B**). At N192, by contrast, the Man6–Man8 glycoforms already had lifetimes matching or exceeding that of PD-L1 (**Figures 7C and S7C–F**). Furthermore, processed forms accounted for only 0.032% of the glycopeptide signal at N192, compared with 45.6% at N200. Indeed, N192 was identified as a persistent HM site in our analysis above. Together, these structural, compositional, and importantly the kinetic differences led us to hypothesize that although N192 dominated the glycopeptide signal, N200 was the principal glycosite stabilizing PD-L1 in RKO cells.

**Figure 7.**
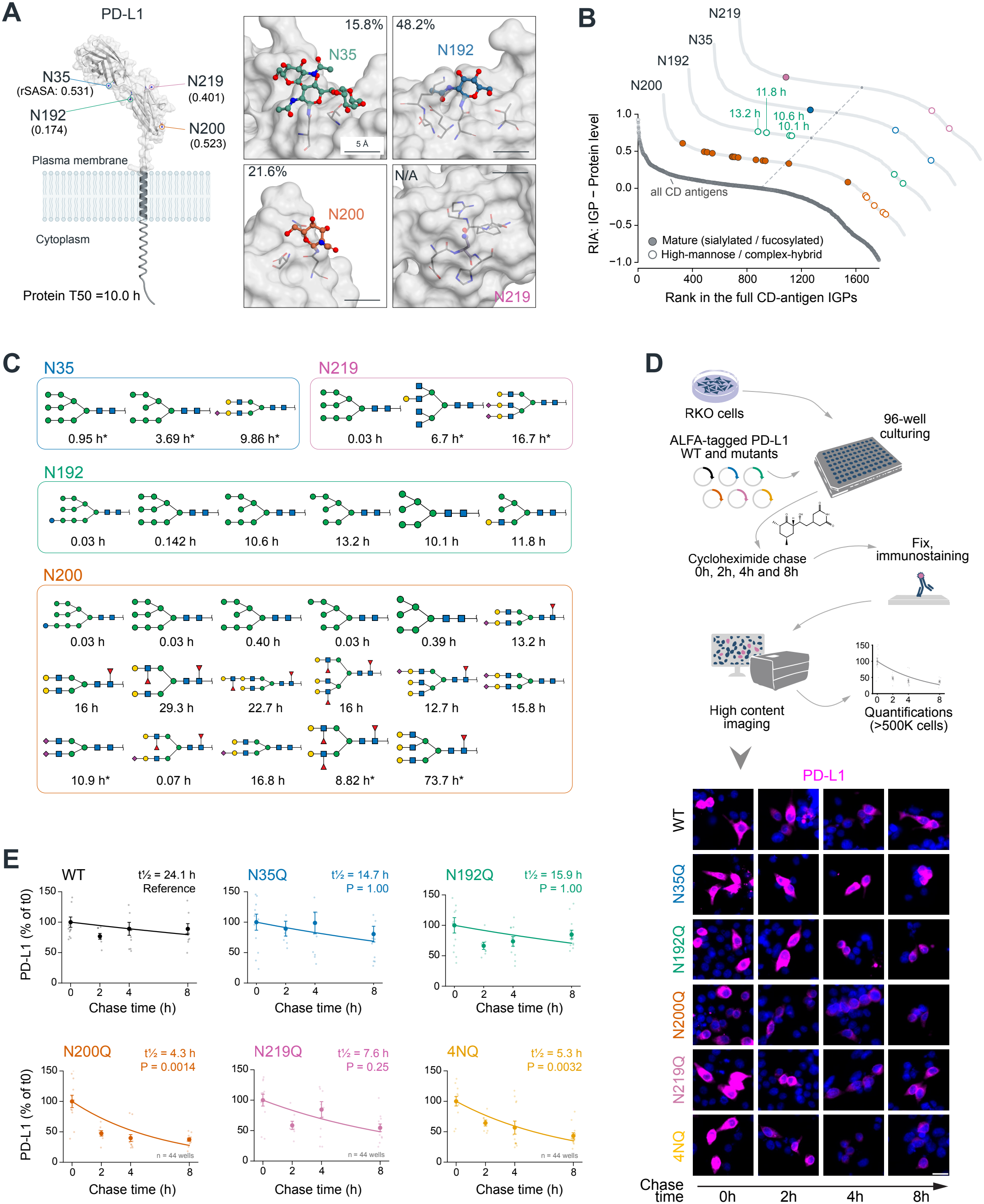
Glycosylation at N200 stabilizes PD-L1 in RKO cells. (A) Relative solvent-accessible surface area (rSASA) of Asn at the four PD-L1 glycosites in the model. Inset percentages give the buried fraction of the first core GlcNAc in the experimental structure (PDB 7TPS, chain B). NA, PDB information not available. Scale bars, 5 Å. (B) CD-antigen glycopeptides in RKO cells ranked by the difference in unlabeled fraction (glycopeptide minus parent protein). Each layer highlights one PD-L1 site. Positive values indicate slower glycopeptide turnover (see Methods). (C) Apparent half-lives (T_50_, h) of PD-L1 glycoforms by site. Each drawing illustrates one possible structure for the measured composition. Asterisks mark estimates from the loss of the unlabeled fraction when a JUMPt fit was unavailable. (D) Cycloheximide chase of ALFA-tagged wild-type (WT) PD-L1, four single-site Asn-to-Gln mutants and the quadruple mutant (4NQ) in RKO cells. Representative images show PD-L1 (magenta) and nuclei (blue) at 0, 2, 4 and 8 h. Scale bar, 20 µm. (E) PD-L1 fluorescence per well, normalized to total-protein staining and to 0 h within each construct and experiment. Pale points show individual wells (261 across three independent experiments). Dark points show means ± SEM across wells. Half-lives beyond the 8 h chase are extrapolated from exponential fits. A linear model compared mutant and WT decay rates using wells as observations and accounting for experiment. *P* values were Holm-adjusted across five comparisons.

To test this prediction, we used immunofluorescence imaging with single-cell segmentation to compare wild-type PD-L1, four single-site N-to-Q mutants, and a mutant lacking all four glycosites (4NQ) in a cycloheximide chase. After 8 h, 89.0% of wild-type PD-L1 remained, compared with only 37.2% of N200Q and 43.2% of 4NQ (**Figures 7D–E**). Across three independent experiments, N200Q and 4NQ decayed significantly faster than wild type (Holm-adjusted *P* = 0.0014 and 0.0032, respectively). N35Q and N192Q did not differ significantly from wild type; N219Q showed faster decay, but the difference did not reach significance. Whereas a previous work implicated N192, N200, and N219 collectively in PD-L1 stability^22^, our turnover data independently singled out N200, and our experiments show that disrupting this site alone markedly destabilizes PD-L1 in RKO cells.

Finally, the PD-L1 N200-like turnover pattern extended beyond PD-L1. For example, across the 12 cell lines, we identified 40 sites on 27 proteins implicated in cancer immunity, including PD-L1. At each site, no measured high-mannose glycoform outlasted the parent protein, whereas the median T₅₀ of processed forms exceeded that of the parent protein and was at least five times the median for high-mannose forms. Processed forms also accounted for at least 10% of the site’s glycopeptide signal (**Figure S7G**). At CD47 N111 in MCF-7 cells and PVR N120 in RPMI-7951 cells, for example, the median T₅₀ of processed forms was 3.13 and 1.92 times the corresponding parent-protein T₅₀, respectively (**Figures S7H–O**). We suggest that such turnover signatures might help prioritize glycosites on other immune regulators for evaluating their effects on protein stability^74^. Together, GlycoPPT provides an effective framework for identifying glycosites that maintain and potentially regulate protein stability for future functional studies.

## DISCUSSION

N-glycosylation can determine which partners a receptor recognizes, how long it remains at the cell surface, and how rapidly a therapeutic protein is cleared^4,22,75,76^. Unlike phosphorylation and many other post-translational modifications, N-glycosylation often begins with the co-translational transfer of a precursor glycan that can undergo successive rounds of trimming and extension while remaining attached to the same asparagine. Variation in this processing gives rise to site-specific microheterogeneity, and microheterogeneity has been widely associated with cancer, neurodegeneration and other diseases^4–6^. How long these glycans persist together with their protein carriers is however less clear^38^. Mass spectrometry-based N-glycoproteomic studies typically described the glycan compositions detected at each site; a few have also quantified the relative abundance of individual glycoforms at that site. In the present study, we developed pGlycompare to quantify intact glycopeptides in label-free and SILAC experiments. Across 12 human cancer cell lines and 15 mouse sample types, we measured apparent lifetimes for approximately 37,400 site-specific N-glycoforms and abundances for 73,141. GlycoPPT provides the first glycoproteome-wide comparison of site-specific N-glycoform lifetimes with those of their parent proteins in cultured cells and tissues *in vivo*. Our Glycofan plot makes glycoform lifetime heterogeneity visible as a dimension distinct from macroheterogeneity and microheterogeneity. It displays abundance and lifetime together, from individual glycosites through proteins and pathways to whole glycoproteomes. Both the software and the interactive atlas are made fully available for exploration and future studies.

The inclusion of both *in vitro* and *in vivo* systems allowed us to discover an interesting kinetic signature: in both systems, apparent lifetimes increased from Man9 to Man5 in the order of mannose trimming, but the gradient was much steeper in cells. One explanation is that the time required for a newly synthesized backbone to reach the Man5 pool represents a larger fraction of the protein lifetime in rapidly renewing cells than in tissues. Indeed, when we removed the glycans, the steep gradient was largely absent from the deglycosylated peptides, although they reported on the same sites. Blocking mannose trimming with kifunensine increased Man9 labeling at selected time points while reducing labeling of Man8–Man5 and downstream processed forms. Thus, the order in which newly synthesized proteins enter successive glycoform pools leaves a kinetic signature that protein renewal alone cannot explain.

Our datasets uniquely include both the turnover of each glycoform detected and that of its protein backbone. Comparing the two allows us to ask which glycans persist unusually long as the protein matures and at which sites glycosylation might, in turn, significantly influence protein lifetime. Both patterns stood out. *At one set of sites*, high-mannose glycans persisted throughout much of the protein’s lifetime, often in multiple distinct compositions, with little evidence of further processing. High-mannose enrichment in a tumor subtype^20^ may reflect more mature protein retaining the glycan at one site or more newly synthesized copies undergoing mannose trimming at another. In our data, high-mannose signals at TPBG N243 and GLA N139 were both approximately 12-fold higher in MCF-7 than in SK-BR-3 cells. In MCF-7 cells, high-mannose forms at TPBG N243 persisted on the timescale of the backbone, and TPBG was sevenfold more abundant. At GLA N139, by contrast, high-mannose forms were short-lived (median T₅₀, 1.1 h versus 15.2 h for the site-matched backbone), and the estimated GLA synthesis rate was 7.5-fold higher. Understanding what drives glycoform enrichment at individual sites in tumors could suggest where to intervene therapeutically. *The second turnover pattern* emerged at sites where high-mannose forms turned over faster than the parent protein, whereas processed forms largely outlasted it. Although delayed labeling of downstream glycoforms is expected during glycan maturation, using backbone turnover as a reference allowed us to reproducibly quantify these differences, directly compare their magnitude across glycosites, and assess their association with protein stability. On PD-L1, N192 dominated the signal and retained high-mannose glycans, but the less abundant N200 carried processed forms that outlasted PD-L1. Disrupting N200 alone destabilized PD-L1 in RKO cells. It will be interesting to determine whether a given site can switch between these two patterns in different physiological or disease states.

It should be stressed that local structural shielding helps explain why some sites retain high-mannose glycans on mature proteins, but the steady-state structure of a given protein in the fully folded form cannot, on its own, determine how a glycosite is processed. Indeed, of the 158 sites that were evaluable in all 12 cell lines and met our persistence criteria in at least one, only 56 met those criteria in every line. Cell types and tissues can differ substantially in the local availability of enzymes and substrates^11,13^, protein trafficking routes^70^ and rates, proteostasis machinery^77^, and other modifications that affect Golgi membrane cargo, such as S-palmitoylation^78^. Binding partners may themselves affect how long a glycoform remains in a compartment: galectin-3 can delay endocytosis of EGFR and TGF-β receptors by binding branched N-glycans^76^. It is therefore important to measure glycoform lifetimes and persistence in the cells and tissues of interest.

Our datasets can guide glycoform selection for structural studies, functional studies, and biomarker applications. Protein folding can compete with N-glycan attachment^79^ and, as our findings suggest, may also influence subsequent glycan processing. High-mannose glycans may therefore represent not only biosynthetic intermediates but also native end states of site-specific glycosylation^80^. A high-mannose glycan in a recombinant structure may reflect limited processing in the expression host^81^. If lifetime measurements indicate that high mannose persists at the same site in the native tissue, however, that glycoform merits consideration in functional studies of the mature protein. In protein-protein interaction studies, a transient glycoform may be relevant to interactions during folding, whereas a glycoform retained at the cell surface is a better starting point for studying receptor recognition and the functional consequences of binding^82^. Some glycoforms had shorter apparent lifetimes in plasma than in the liver, consistent with circulating glycosidases converting one glycoform into another^72^. When a glycoform serves as a circulating biomarker, the interpretation of a decline in its signal may therefore depend on whether its carrier protein also declines in abundance.

The data in GlycoPPT can also inform research on specific diseases, such as Alzheimer’s disease (AD). In the healthy mouse brain, just ten proteins accounted for 58.6% of the glycopeptide signal, and their glycoforms were longer-lived than those on the remaining proteins. Several high-mannose N-glycans are elevated in the gray matter of patients with AD^83^. This excess signal need not come solely from newly synthesized proteins: functional receptors can reach the neuronal surface with high-mannose glycans intact^70^. Our healthy brain data thus raise two questions for AD: do a few carrier proteins likewise account for most of the excess high-mannose signal, and at which sites are these glycans retained on mature proteins?

## Limitations of the study

Our labeling strategy tracks the protein backbone within each glycoform rather than the glycan itself. Each apparent T₅₀ therefore describes the renewal of a site-specific glycoform pool, not the duration of an individual processing step^39^. Although glycans and protein backbones can be labeled together in cultured cells^84^, a label on the core GlcNAc is retained as Man9 is trimmed to Man5 and cannot by itself resolve the rates of individual trimming steps. This is because a composition-specific T₅₀ may also encompass isomers that differ in branching or linkage but are not distinguished by our MS workflow. On the computational side, JUMPt accounts for lysine recycling but cannot yet model the conversion of one glycoform into another at the same site. Finally, measurements from whole cells and tissues combine intracellular and cell-surface pools. Future studies could combine turnover profiling with organelle fractionation and cell-surface enrichment^85^ to determine how the lifetime of a given glycoform varies with its location.

## RESOURCE AVAILABILITY

### Lead Contact

Further information and requests should be directed to and will be fulfilled by the Lead Contact, Yansheng Liu.

### Materials Availability

Plasmids generated in this study are available from Eugenio F. Fornasiero upon reasonable request.

### Data and Code Availability

The raw mass spectrometry data and corresponding database search results have been deposited with the ProteomeXchange Consortium via the PRIDE partner repository^86^. pGlycompare was developed in Python. The latest version of the software and its user manual are freely available on GitHub (https://github.com/yslproteomics/pGlycompare).

## ACKNOWLEDGMENTS

We thank Drs Ilaria Arigoni-Affolter, Mark A. Lemmon, Daryl Klein, Wenguang Shao, and Ruedi Aebersold for their critical comments and feedback on this work. We thank Dr. Pengyun Gong for the assistance in pGlycoquant analysis and Dr. Thomas Villiger for the assistance in ODE modeling. Y.L. thanks Yale University start-up funds and the Yale Cancer Center (YCC) Class of 1961 Cancer Research Award for supporting this work. J.P. thanks the support from American Lebanese Syrian Associated Charities (ALSAC). C.L. thanks the support from National Natural Science Foundation of China (NSFC) project/grant number 22674012. J.Z. thanks the support from Capital Health Research and Development of Special grants of China (Grant No. 2024-1-2041). E.F.F. thanks the support from the German Research Foundation (Deutsche Forschungsgemeinschaft, DFG) through grants SFB1286/C12 and FO 1342/1-5.

## AUTHOR CONTRIBUTIONS

Y.D. and W.L. prepared all samples for mass spectrometry and performed the MS measurements. Y.D. prepared the whole data basis for the study. Y.D. and Y.L. co-led the data analysis and prepared the results, methods, figures, and tables. Y.L. designed the GlycoPPT web portal and developed the web portal with Codex. C.L., Y.G., Y.Y., and J.Z. led the design and development of pGlycompare and assisted with pGlycompare data quality checking. S.W. and A.D. assisted with JUMPt analysis and half-life calculations. S.W. also contributed to the design of plots in GlycoPPT. E.F.F. and Y.L. designed the PD-L1 validation experiments. Y.W., X.S., and E.F.F. performed and summarized the PD-L1 validation experiments. S.Q. and D.K. assisted with data analysis. Y.J. assisted with *in vivo* SILAC labeling of mice and tissue collection under the supervision of J.P.. Y.L. conceptualized the whole study. Y.D. and Y.L. wrote the initial manuscript. All authors contributed to the writing and editing of the final manuscript.

## DECLARATION OF GENERATIVE AI AND AI-ASSISTED TECHNOLOGIES IN THE MANUSCRIPT PREPARATION PROCESS

We used ChatGPT/Codex (OpenAI) and Claude (Anthropic) to generate R and Python for data visualization, assist in verifying numerical results against the underlying data, assist in the creation of schematic illustrations and improve the clarity and readability of the manuscript. The authors carefully reviewed the generated code, numerical checks, and revised text and take full responsibility for the final manuscript.

## SUPPLEMENTAL INFORMATION

**Document S1.** Figures S1–S7

## METHODS

### KEY RESOURCES TABLE

| **REAGENT or RESOURCE** | **SOURCE** | **IDENTIFIER** |
|---|---|---|
| **Antibodies** |  |  |
| FluoTag-X2 anti-ALFA nanobody, abberior STAR 635P-conjugated | NanoTag Biotechnologies | Cat# N1502-Ab635P-L; RRID: AB_3075979 |
| **Biological samples** |  |  |
| Mouse tissue and plasma samples from in vivo pSILAC labeling | Li et al.<sup>36</sup> | N/A |
| **Chemicals, peptides, and recombinant proteins** |  |  |
| DMEM, high glucose | Gibco | Cat# 10564011 |
| RPMI-1640 medium | Gibco | Cat# 72400047 |
| EMEM medium | Cytion | Cat# 820100a |
| Fetal bovine serum (FBS) | Gibco | Cat# 26140079 |
| Fetal bovine serum (FBS), for RKO imaging experiments | Bio&SELL | Cat# FBS.S.0615HI |
| MEM non-essential amino acids (NEAA) | Gibco | Cat# 11140050 |
| Penicillin-Streptomycin | Gibco | Cat# 15140122 |
| SILAC RPMI-1640 medium (Arg/Lys-free) | Thermo Fisher | Cat# 88365 |
| SILAC DMEM (Arg/Lys-free) | Thermo Fisher | Cat# 88364 |
| Dialyzed fetal bovine serum (FBS) | Thermo Fisher | Cat# 26400044 |
| Heavy L-Arginine·HCl (<sup>13</sup>C<sub>6</sub>, <sup>15</sup>N<sub>4</sub>; >98%) | Cortecnet | Cat# CCN250P1 |
| Heavy L-Lysine·2HCl (<sup>13</sup>C<sub>6</sub>, <sup>15</sup>N<sub>2</sub>; >98%) | Cortecnet | Cat# CCN1800P1 |
| L-Proline | Sigma-Aldrich | Cat# P5607 |
| L-LYSINE [13C6, 99%] MOUSE FEED KIT | Cambridge Isotope Laboratories | Cat# MLK-LYS-C |
| 100% light lysine food | Cambridge Isotope Laboratories | Cat# MLK-LYS-C |
| Swainsonine (SWA) | Cayman Chemical | Cat# 16860 |
| Kifunensine (KIF) | Cayman Chemical | Cat# 10009437 |
| NGI-1 | Tocris | Cat# 6652 |
| Lipofectamine 2000 transfection reagent | Invitrogen | Cat# 11668019 |
| Cycloheximide | Sigma-Aldrich | Cat# C4859 |
| Paraformaldehyde (PFA) | Sigma-Aldrich | Cat# P6148 |
| Normal goat serum (NGS) | Biozol | Cat# LIN-ENG1000-500 |
| Triton X-100 | Sigma-Aldrich | Cat# X100 |
| Alexa Fluor 488 NHS ester | Invitrogen | Cat# A20000 |
| Urea | Sigma-Aldrich | Cat# U5218 |
| cOmplete protease inhibitor cocktail | Roche | Cat# 04693116001 |
| PhosSTOP phosphatase inhibitor cocktail | Roche | Cat# 04906845001 |
| HEPES | Sigma-Aldrich | Cat# H4034 |
| Sodium deoxycholate | Thermo Fisher | Cat# 89904 |
| Dithiothreitol (DTT) | Sigma-Aldrich | Cat# D0632 |
| Iodoacetamide (IAA) | Sigma-Aldrich | Cat# I1149 |
| **REAGENT or RESOURCE** | **SOURCE** | **IDENTIFIER** |
| Ammonium bicarbonate (NH<sub>4</sub>HCO<sub>3</sub>) | Sigma-Aldrich | Cat# 09830 |
| Sequencing-grade porcine trypsin (cell samples) | Promega | Cat# V5111 |
| Trypsin (tissue samples) | Promega | Cat# V5113 |
| Lys-C | Wako | Cat# 125-05061 |
| PNGase F (glycerol-free) | New England Biolabs | Cat# P0705 |
| N-Glycosidase F | Roche | Cat# 11365169001 |
| ZIC-HILIC material (5 μm, 200 Å), obtained from a SeQuant ZIC-HILIC HPLC column | Merck | Cat# 1.50458.0001 |
| Trifluoroacetic acid (TFA) | Thermo Fisher | Cat# 85183 |
| LC-MS grade acetonitrile | Thermo Fisher | Cat# 85188 |
| Formic acid | Thermo Fisher | Cat# 85178 |
| Sep-Pak C18 column | Waters | Cat# WAT023590 |
| **Critical commercial assays** |  |  |
| Bradford protein assay | Bio-Rad | Cat# 5000201 |
| **Deposited data** |  |  |
| GlycoPPT web resource | This paper | https://yslproteomics.shinyapps.io/GlycoPPT/ |
| pGlycompare source code | This paper | GitHub:https://github.com/yslproteomics/pGlycompare |
| Mouse tissue protein abundance and turnover data | Li et al.<sup>36</sup> | ProteomeXchange Consortium: PXD055942 |
| Experimental protein structures | RCSB Protein Data Bank;<sup>87</sup> | https://www.rcsb.org/ |
| Predicted protein structure models | AlphaFold Protein Structure Database;<sup>88</sup> | https://alphafold.ebi.ac.uk/ |
| **Experimental models: Cell lines** |  |  |
| Human: HeLa 5 (HeLa S3) cervical cancer cells | Liu et al.<sup>45</sup> | ATCC Cat# CCL-2.2 |
| Human: HeLa 7 cervical cancer cells | Liu et al.<sup>45</sup> | ATCC Cat# CCL-2 |
| Human: HeLa 8 (HeLa Kyoto) cervical cancer cells | Liu et al.<sup>45</sup> | RRID: CVCL_1922 |
| Human: RPMI-7951 melanoma cells | ATCC | Cat# HTB-66 |
| Human: A375 melanoma cells | ATCC | Cat# CRL-1619 |
| Human: SH-4 melanoma cells | ATCC | Cat# CRL-7724 |
| Human: SW48 colorectal cancer cells | ATCC | Cat# CCL-231 |
| Human: SNU61 colorectal cancer cells | Gift from Dr. Prem Subramaniam (Columbia University) | RRID: CVCL_5078 |
| Human: RKO colorectal cancer cells (proteomics experiments) | Gift from Dr. Prem Subramaniam (Columbia University) | ATCC Cat# CRL-2577 |
| Human: MCF-7 breast cancer cells | ATCC | Cat# HTB-22 |
| Human: SK-BR-3 breast cancer cells | ATCC | Cat# HTB-30 |
| Human: T-47D breast cancer cells | ATCC | Cat# HTB-133 |
| Human: RKO colorectal carcinoma cells (transfection and imaging experiments) | Cytion | Cat# 305035 |
| **REAGENT or RESOURCE** | **SOURCE** | **IDENTIFIER** |
| **Experimental models: Organisms/strains** |  |  |
| Mouse: Wild-type, C57BL/6J background, male | Li et al.<sup>36</sup> | N/A |
| **Recombinant DNA** |  |  |
| pGS-CMV backbone | GenScript | N/A |
| pGS-CMV-PD-L1 (CD274, NM_014143.4)-2×ALFA, wild type | This paper | N/A |
| pGS-CMV-PD-L1-2×ALFA N35Q | This paper | N/A |
| pGS-CMV-PD-L1-2×ALFA N192Q | This paper | N/A |
| pGS-CMV-PD-L1-2×ALFA N200Q | This paper | N/A |
| pGS-CMV-PD-L1-2×ALFA N219Q | This paper | N/A |
| pGS-CMV-PD-L1-2×ALFA 4NQ (N35Q/N192Q/N200Q/N219Q) | This paper | N/A |
| **Software and algorithms** |  |  |
| pGlycompare | This paper | GitHub:https://github.com/yslproteomics/pGlycompare |
| pGlyco 3.0 | Zeng et al.<sup>25</sup> | https://github.com/pFindStudio/pGlyco3 |
| pGlycoQuant v202401 | Kong et al.<sup>33</sup> | https://github.com/Power-Quant/pGlycoQuant |
| FragPipe v22.0 (MSFragger v4.1, MSFragger-Glyco) | Nesvizhskii lab | https://fragpipe.nesvilab.org/<br>https://msfragger.nesvilab.org/ |
| Spectronaut v19.2–19.9 | Biognosys, Inc. | N/A |
| JUMPt v1.1.1 | Peng Lab | https://github.com/JUMPSuite/JUMPt |
| MATLAB R2024a (24.1.0.2837808) | MathWorks | https://www.mathworks.com |
| Python 3.11 | Python Software Foundation | https://www.python.org/ |
| NumPy | NumPy developers | https://numpy.org/ |
| pandas | pandas development team | https://pandas.pydata.org/ |
| SciPy | SciPy developers | https://scipy.org/ |
| statsmodels | statsmodels developers | https://www.statsmodels.org/ |
| Matplotlib | Matplotlib developers | https://matplotlib.org/ |
| Biopython | Biopython developers | https://biopython.org/ |
| R 4.6.1 | R Core Team | https://www.r-project.org/ |
| ggplot2 | Wickham H. | https://ggplot2.tidyverse.org/ |
| data.table | Dowle M. et al. | https://rdatatable.gitlab.io/data.table/ |
| Fiji/ImageJ | Schindelin et al.<sup>89</sup> | https://imagej.net/software/fiji/ |
| PyMOL | Schrödinger, LLC | https://pymol.org/ |
| Shiny / shinyapps.io | Posit | https://www.shinyapps.io/ |
| Adobe Illustrator 30.8 | Adobe | https://www.adobe.com/products/illustrator.html |
| BioRender | BioRender | https://www.biorender.com/ |
| **Other** |  |  |
| Orbitrap Fusion Lumos Tribrid mass spectrometer | Thermo Fisher | N/A |
| NanoFlex nano-electrospray ion source | Thermo Fisher | N/A |
| EASY-nLC 1200 system | Thermo Fisher | Cat# LC140 |
| nanoLC column (75 μm × 50 cm) | CoAnn Technologies | Cat# HEB07505001718I |
| **REAGENT or RESOURCE** | **SOURCE** | **IDENTIFIER** |
| Column oven | Sonation GmbH | Cat# PRSO-V1 |
| VialTweeter sonicator | Hielscher Ultrasound Technology | N/A |
| SpeedVac vacuum concentrator | Thermo Fisher | Cat# SPD121 |
| BioTek Cytation 3 Cell Imaging Multi-Mode Reader | Agilent | N/A |

### EXPERIMENTAL MODEL AND SUBJECT DETAILS

Male wild-type mice on a C57BL/6J background, approximately 9 months of age, were used for in vivo N-glycoproteome turnover profiling. Housing conditions and ethical approval are described under “In vivo pSILAC labeling and sample preparation”.

## METHOD DETAILS

### N-glycoproteomics Terminology clarification

An intact glycopeptide (IGP) is a peptide detected by mass spectrometry with its N-glycan attached. In our analyses, site-specific N-glycoform and glycoform all denote a unique combination of parent protein, N-glycosylation site (glycosite), and assigned glycan composition. When all three match, multiple IGPs can represent the same glycoform despite differences in peptide sequence (e.g., due to missed cleavages) or peptide modifications (e.g., methionine oxidation). Glycan state was used to describe the composition or class of the glycan at a given site.

### Development of pGlycompare

pGlycompare was developed to address the limitations of pGlycoQuant^33^ in large-scale label-free and SILAC-based quantification of N-glycoproteomic data. The pGlycompare workflow consists of three steps: (1) reading identification results and calibrating retention times, (2) match-between-runs (MBR) analysis, and (3) false quantitation rate (FQR) estimation and quantification.

#### Step 1

Reading identification results and calibrating retention times. pGlycompare first imports high-confidence glycopeptide-spectrum matches (GPSMs) from pGlyco 3.0 and MSFragger-Glyco. Retention times are then calibrated pairwise between runs using a segment-based strategy adapted from the coarse-alignment step of DeepRTAlign.^46^ For each pair of runs, IGPs identified in both runs serve as anchors. Within each segment, the retention time shift between the two runs and its variability are estimated. These estimates define the retention time window used in the subsequent MBR analysis.

#### Step 2

MBR analysis. pGlycompare provides two MBR algorithms: MBR for label-free data and multi-channel MBR for SILAC-labeled data.

##### MBR for label-free data

As in pGlycoQuant, pGlycompare constructs a MS1 chromatogram for each isotopic peak of a glycopeptide; these isotopic chromatograms are referred to as "evidence". For a glycopeptide identified in one run, pGlycompare constructs its evidence from the full MS scans (reference evidence) and searches another run for evidence with the same precursor mass (candidate evidence). Specifically, isotopic chromatograms are enumerated as candidate evidence from the start to the end of the retention time window defined in Step 1. A matching score between the reference evidence and each candidate is calculated with the trained machine-learning evidence-matching model of pGlycoQuant. The candidate with the highest matching score is selected to obtain the quantification result in that run.

##### Multi-channel MBR for SILAC-labeled data

pGlycompare supports multiple labeling channels. In this study, we used two channels (light and heavy). For each glycopeptide identified in either the light or the heavy channel of a run, pGlycompare extracts evidence of both light and heavy channels. Then, the evidence from the two channels is combined into dual-channel evidence by summing the intensities of corresponding isotopic peaks point-wise across MS1 scans, preserving the same data structure as label-free evidence:

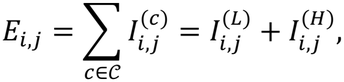

where 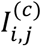 denotes the intensity of the *i*th isotopic peak relative to the monoisotopic peak of channel *c* at the *j*th MS1 scan, *C* = {*L*, *H*} denotes the set of labeling channels, and *E_i,j_* denotes the corresponding intensity in the combined evidence matrix.

Dual-channel evidence is then matched across runs with the machine-learning model, following the same procedure as for label-free data, and the match with the highest score is used for quantification.

#### Step 3

FQR estimation and quantification. FQR is estimated as in pGlycoQuant, and quantification results with FQR < 0.01 for the GPSMs are retained. For label-free data, glycopeptide intensities are quantified in the same manner as in pGlycoQuant. For SILAC-labeled data, the area under the curve of the second isotopic peak (M+2) is extracted as the glycopeptide intensity by default; alternatively, the M+1 peak or the sum of all isotopic peaks can be selected for following deconvolution. Overlapping light and heavy signals are deconvolved using theoretical isotope distributions calculated with eMass,^47^ following previously described overlap-correction approaches.^90,91^ Specifically, the estimated light-channel contribution is subtracted from each selected isotopic peak of the heavy channel, and negative corrected values are set to zero. The light-channel intensity is kept as measured, without reverse subtraction. Finally, the extracted intensities are converted to total channel intensities by normalization to the summed theoretical abundance of the selected isotopic peaks.^48,91^

### Cell culture

Twelve human cancer cell lines were used in this study, three from each of four cancer types: cervical cancer, melanoma, colorectal cancer and breast cancer. The cervical cancer lines were three of the 14 HeLa strains profiled in our earlier multi-omic study,^45^ namely HeLa5 (HeLa S3, ATCC CCL-2.2), HeLa7 (ATCC CCL-2) and HeLa8 (HeLa Kyoto; RRID:CVCL_1922). The melanoma lines RPMI-7951 (ATCC HTB-66), A375 (ATCC CRL-1619) and SH-4 (ATCC CRL-7724), the colorectal cancer line SW48 (ATCC CCL-231), and the breast cancer lines MCF-7 (ATCC HTB-22), SK-BR-3 (ATCC HTB-30) and T-47D (ATCC HTB-133) were obtained from the American Type Culture Collection (ATCC). The colorectal cancer lines SNU61 (RRID: CVCL_5078) and RKO (ATCC CRL-2577) were a gift from Dr. Prem Subramaniam (Columbia University). SW48 and RKO were grown in RPMI-1640 medium (Gibco, #72400047), and all other lines in DMEM (Gibco, #10564011); both media were supplemented with 10% fetal bovine serum (FBS; Gibco, #26140079) and penicillin/streptomycin (Gibco, #15140122). All cultures were maintained at 37 °C in a humidified incubator with 5% CO₂. Cells grown in this standard, unlabeled medium following ATCC instructions and were used to prepare the samples for total proteome quantification. For each of the twelve cell lines, samples for total proteome analysis were prepared in three biological replicates.

### Cell pSILAC experiments

Pulsed SILAC (pSILAC) labeling was performed as described previously,^34^ with minor modifications. Arginine- and lysine-free SILAC DMEM (Thermo Fisher, #88364) and SILAC RPMI-1640 (Thermo Fisher, #88365) were each supplemented with 10% dialyzed FBS (Thermo Fisher, #26400044) and the same penicillin/streptomycin solution used for routine culture. SW48 and RKO were labeled in SILAC RPMI-1640 and all other cell lines in SILAC DMEM, matching their routine culture media. Heavy L-arginine·HCl (¹³C₆, ¹⁵N₄; purity >98%; Cortecnet, #CCN250P1) and heavy L-lysine·2HCl (¹³C₆, ¹⁵N₂; purity >98%; Cortecnet, #CCN1800P1), added to each medium as described previously.^34^ L-proline (Sigma-Aldrich, #P5607) was additionally supplemented at 400 mg/L to suppress the metabolic conversion of arginine to proline.^92^ Before labeling, cells were seeded at 40%–50% confluence and grown for 24 h in regular light medium (DMEM or RPMI-1640 with 10% FBS and penicillin/streptomycin, as for routine culture) at 37 °C in a humidified incubator with 5% CO₂. Labeling was initiated by replacing the light medium with heavy SILAC medium after a brief PBS wash. Cells were harvested before labeling (0 h) and after 1, 4 and 12 h of labeling, with three biological replicates per time point for each cell line. At each time point, cells were washed three times with ice-cold PBS and snap-frozen in liquid nitrogen. Cells were then covered with 10 M urea containing cOmplete protease inhibitor cocktail (Roche, #4693116001), scraped off the dish and stored at −80 °C until further processing.

### pSILAC labeling during glycosylation inhibitor treatment

SK-BR-3 (HER2+) and T-47D (ER+/PR+) cells were seeded and cultured in unlabeled DMEM as described above. At 0 h, labeling and treatment were initiated simultaneously by switching cells to heavy SILAC DMEM (prepared as described above) containing 20 µM swainsonine (SWA; Cayman Chemical, #16860), 10 µM kifunensine (KIF; Cayman Chemical, #10009437), 20 µM NGI-1 (Tocris, #6652), or DMSO alone.^11,93^ Inhibitor stocks were prepared in DMSO. Each condition received 10 µL of the corresponding stock or DMSO per 5 mL of medium, yielding a final DMSO concentration of 0.2% (v/v). For each cell line, all four conditions were run in parallel, with one vehicle control group shared across the three inhibitor treatments. Cells were harvested as described above at 0.5, 1, 2, 4, 6, 8, 10, 12 and 24 h after the medium switch, with two independent biological replicates per cell line, condition and time point. Samples from all nine time points were used for IGP enrichment and analysis. Samples collected at 1, 4, 12 and 24 h were also subjected to total proteome analysis to provide a protein-level reference.

### Cell protein extraction and digestion

Cell lysates were sonicated for 2 min at 4 °C with a VialTweeter sonicator (Hielscher-Ultrasound Technology),^45^ and insoluble material was removed by centrifugation at 20,000 × g for 1 h at 4 °C. Protein concentrations in the supernatants were measured with the Bio-Rad Bradford assay (#5000201). Proteins were reduced with 10 mM dithiothreitol (DTT; Sigma-Aldrich, #D0632) for 1 h at 56 °C and then alkylated with 20 mM iodoacetamide (IAA; Sigma-Aldrich, #I1149) for 45 min at room temperature in the dark. Samples were diluted with 100 mM NH₄HCO₃ (Sigma-Aldrich, #09830) to a final urea concentration below 1 M and digested overnight at 37 °C with sequencing-grade porcine trypsin (Promega, #V5111) at an enzyme-to-protein ratio of 1:20. Peptides were desalted on C18 MacroSpin columns (The Nest Group), and the final peptide amount was measured on a NanoDrop spectrophotometer (Thermo Fisher).

### *In vivo* pSILAC labeling and sample preparation

The mouse tissue and plasma samples analyzed in this study were those generated in our previous study of protein turnover across mouse tissues.^36^ For completeness, the animals, in vivo pSILAC labeling and sample preparation are briefly described here. Male wild-type mice on a C57BL/6J background were used at about 9 months of age. Animals were housed in the Animal Resources Center of St. Jude Children’s Research Hospital under a 12 h light/12 h dark cycle at constant temperature and humidity, with free access to food and water. All procedures involving animals complied with the Guide for the Care and Use of Laboratory Animals and were approved by the Institutional Animal Care and Use Committee (IACUC) of St. Jude Children’s Research Hospital. Metabolic labeling in vivo was achieved by feeding each mouse 5 g per day of SILAC diet (Mouse Express L-LYSINE [¹³C₆, 99%] MOUSE FEED kit, Cambridge Isotope Laboratories, #MLK-LYS-C). To limit disturbance of protein homeostasis caused by the change in diet, mice first received SILAC diet containing only light lysine for 3 days before being switched to the heavy diet. Mice were euthanized by cervical dislocation on day 8 and day 32 of labeling, and plasma was collected on day 8 and day 16. Two mice served as independent biological replicates at each time point (N = 2). The samples comprised six peripheral tissues (heart, liver, spleen, lung, kidney and gut), plasma, and eight brain regions (cerebellum, frontal cortex, striatum, substantia nigra, thalamus, amygdala, entorhinal cortex and olfactory bulb). Each sample was frozen in liquid nitrogen immediately after collection and stored at −80 °C. Label-free tissue samples were also analyzed in two biological replicates.

Proteins were extracted and digested as previously reported^36^. About 20 mg of each tissue was homogenized with a Bullet Blender at 4 °C in ∼200 μL of lysis buffer composed of 8 M urea, 50 mM HEPES (pH 8.5), 0.5% sodium deoxycholate and PhosSTOP phosphatase inhibitor (Roche, #4906845001), and protein content was determined by BCA assay. Lysate containing ∼1 mg of protein was first digested with Lys-C (Wako, #12505061; 1:100, w/w) in lysis buffer for 3 h at 21 °C. After a fourfold dilution with 50 mM HEPES (pH 8.5), which lowered urea to 2 M, trypsin (Promega, #V5113; 1:50, w/w) was added and digestion continued overnight at 21 °C; this relatively low temperature gives efficient digestion while limiting carbamylation by urea. Peptides were then reduced with 1 mM DTT for 2 h and alkylated with 10 mM iodoacetamide for 30 min in the dark, after which residual iodoacetamide was quenched by raising DTT to 30 mM for 30 min at room temperature. Following acidification with 1% trifluoroacetic acid, peptides were desalted on Sep-Pak C18 cartridges (Waters, #WAT023590) and dried in a SpeedVac.

### Glycopeptide enrichment for both in vivo and in vitro samples

Intact glycopeptides were enriched by zwitterionic hydrophilic interaction liquid chromatography (ZIC-HILIC).^43^ For each sample, a microcolumn was packed with 20 mg of ZIC-HILIC material (5 μm, 200 Å) obtained from a SeQuant ZIC-HILIC HPLC column (250 × 4.6 mm; Merck, #1.50458.0001). The microcolumn was conditioned three times with elution buffer [0.1% (v/v) trifluoroacetic acid] and then equilibrated three times with loading buffer [80% (v/v) acetonitrile, 1% (v/v) trifluoroacetic acid]. Digested peptides (400 μg) were dissolved in 300 μL of loading buffer and loaded onto the microcolumn; the flow-through was reapplied three additional times (four passes in total). Non-glycosylated peptides were removed by washing three times with loading buffer. Glycopeptides were eluted twice with elution buffer, and the pooled eluates were dried in a SpeedVac and stored at −80 °C until LC-MS analysis.

### Enzymatic deglycosylation of enriched glycopeptides

For each sample, the glycopeptide fraction enriched from 400 µg of total peptides was reconstituted in 20 µL of 100 mM NH₄HCO₃. Two commercial PNGase F preparations were added to the same reaction: 1 µL from New England Biolabs (PNGase F, glycerol-free; 500 U, #P0705) and 0.5 µL from Roche (0.5 U, #11365169001), with activity units as defined by the respective manufacturers. After incubation at 37 °C for 12 h, the reaction mixtures were dried in a SpeedVac, and the deglycosylated peptides were analyzed by data-independent acquisition mass spectrometry (DIA-MS; see below).

### Mass spectrometry analysis of intact glycopeptides

Intact glycopeptides (IGPs) from all pSILAC and label-free samples of cells and tissues were analyzed on an Orbitrap Fusion Lumos Tribrid mass spectrometer equipped with a NanoFlex nano-electrospray source and operated with Xcalibur software (all Thermo Fisher). Chromatographic separation was performed on an EASY-nLC 1200 system (Thermo Fisher) using a 75 μm × 50 cm column (CoAnn Technology), with the temperature controlled at 60 °C using a column oven (PRSO-V1, Sonation). Peptides were eluted at 300 nL/min with a 240-min gradient of 4%–37% buffer B (80% acetonitrile, 0.1% formic acid), with 0.1% formic acid in water as buffer A. Data were acquired in data-dependent acquisition (DDA) mode with a 2-s cycle time. MS1 spectra were recorded in profile mode at a resolution of 60,000 (at m/z 200) over m/z 350–1800, with an AGC target of 2 × 10⁵ and a maximum injection time of 100 ms. Dynamic exclusion was applied for 45 s after a single occurrence (±10 ppm), and isotopes were excluded. Selected precursors were isolated in the quadrupole with a 0.7 m/z window and fragmented by stepped HCD at normalized collision energies of 20%, 30% and 40%.^18^ MS2 spectra were recorded in centroid mode at a resolution of 50,000 (at m/z 200), with an AGC target of 5 × 10⁵ and a maximum injection time of 250 ms. For intact glycopeptides from inhibitor-treated cells, a 120-min gradient was used, with all other MS settings unchanged.

### DIA-MS analysis of total proteome and deglycosylated peptides

Total proteome and deglycosylated peptide samples were analyzed on the same LC-MS system as described above. Label-free and pSILAC total proteome samples from cells were measured by BoxCarmax-DIA,^34,54^ a method optimized for protein turnover analysis. In this method, each sample was injected four times with a 60-min gradient, and the complementary MS1 BoxCar scans from the four injections were combined to cover the full MS1 range. MS1 spectra were acquired at a resolution of 120,000 (at m/z 200), with an AGC target of 2 × 10⁶ and a maximum injection time of 256 ms. MS2 spectra were acquired at a resolution of 30,000 (at m/z 200) over m/z 200–1800, with an AGC target of 1.5 × 10⁶, a maximum injection time of 50 ms and a normalized HCD collision energy of 28%. Total proteome samples from inhibitor-treated cells and deglycosylated peptide samples were measured by conventional DIA with a 150-min gradient. Each cycle comprised one MS1 scan followed by 33 variable-width MS2 windows.^92^ MS1 spectra covered m/z 350–1650 at a resolution of 120,000 (at m/z 200), with an AGC target of 2 × 10⁶ and a maximum injection time of 50 ms. MS2 spectra were acquired with the same resolution, m/z range, AGC target and collision energy as for BoxCarmax-DIA, but with a maximum injection time of 52 ms. In all DIA methods, MS1 and MS2 spectra were acquired in profile mode. Total proteome data for mouse tissues were obtained from our previous study.^36^

### PD-L1 N-glycosylation-site mutation, cycloheximide chase treatment and imaging analysis

Human colorectal carcinoma RKO cells (Cytion, #305035) were cultured at 37 °C, 5% CO₂ in EMEM medium (Cytion, #820100a) supplemented with 10% FBS (Bio&SELL, #FBS.S.0615HI), 1% NEAA (Gibco, #11140050), and 1% Penicillin-Streptomycin (Gibco, #15140122). According to the manufacturer’s quality-control information, the cell line was authenticated by STR profiling and tested for mycoplasma contamination using PCR-based assay. The human PD-L1 (CD274) coding sequence (NCBI Gene ID 29126; NM_014143.4, transcript variant 1, mRNA), tagged with a tandem ALFA epitope (2×ALFA), was synthesized and cloned into a pGS-CMV backbone (GenScript) to generate wild-type PD-L1 and five N-glycosylation-site mutants: N35Q, N192Q, N200Q, N219Q, and a quadruple mutant in which all four sites are mutated (4NQ). Constructs were verified by Sanger sequencing. Cells were cultured in 96-well plates and transfected with the indicated PD-L1-ALFA construct using Lipofectamine 2000 transfection reagent (Invitrogen, #11668019) according to the manufacturer’s instructions. For each well, 0.15 µg plasmid DNA and 0.30 µL Lipofectamine 2000 diluted in Opti-MEM were used for the transfection. At 36 h post-transfection, cells were treated with 100 µg/mL cycloheximide to block new protein synthesis and chased for 0, 2, 4 or 8 h. Three independent transfection/chase experiments were performed with four replicate wells per condition, imaged at 0, 2, 4 and 8 h (2 h in two of the three experiments).

Cells were fixed with 4% paraformaldehyde (PFA; Sigma-Aldrich, #P6148) for 20 min and permeabilized with 10% Normal Goat Serum (NGS; Biozol, #LIN-ENG1000-500) and 0.1% Triton X-100 (Sigma-Aldrich, #X100) in PBS. PD-L1-ALFA was detected with an anti-ALFA nanobody conjugated to abberior STAR 635P (FluoTag-X2 anti-ALFA STAR635P Nanobody; NanoTag Biotechnologies, #N1502-Ab635P-L) and imaged in the CY5 channel. Alexa 488 NHS-ester staining was performed at 4 µg/mL for 3 min and used as total protein normalizer and to define the area of each cell. Channels were acquired in parallel; the 488 NHS-ester staining was used both to delineate individual cell boundaries for image segmentation and as the total-protein normalizer for the CY5 signal (see below). Plates were imaged on a BioTek Cytation 3 Cell Imaging Multi-Mode Reader (Agilent) using a 20× objective, in three channels: DAPI (377/447 nm), GFP (469/525 nm) and CY5 (628/685 nm). Twenty-five fields (5×5 montage) were acquired per well. DAPI was acquired but not used in this analysis. Images were processed with a custom Fiji/ImageJ macro. The green channel (Alexa 488 NHS-ester staining) was background-flattened (rolling-ball radius, 200 px), thresholded (6,000–65,535 grey values), and segmented into individual cell objects by watershed segmentation (minimum object size, 20 px²; objects touching the image edge were excluded). CY5 intensity was measured within each resulting single-cell region of interest. For each channel, local background was estimated per image as the median pixel intensity outside the combined cell mask and subtracted before per-cell intensities were computed. GFP and CY5 images were paired by field number, not by acquisition order, to prevent field misassignment between channels. For each well, a ratiometric turnover measure was calculated as the summed CY5 integrated density divided by the summed GFP integrated density across all qualifying cells in that well.

## QUANTIFICATION AND STATISTICAL ANALYSIS

### pGlyco 3.0

The cell and tissue glycoproteomic datasets were searched separately with pGlyco 3.0 ^25^ against the reviewed Swiss-Prot *Homo sapiens* database (20,421 entries, released in April 2025) and the reviewed Swiss-Prot *Mus musculus* database (17,240 entries, released in June 2025), respectively, both downloaded from UniProt. Trypsin was specified as the protease, with up to two missed cleavages allowed. Precursor and fragment mass tolerances were set to 10 and 20 ppm, respectively. Carbamidomethylation of cysteine was set as a fixed modification, and oxidation of methionine and acetylation of protein N-termini were set as variable modifications. For the cell pSILAC data, Lys8 (Label_C13(6)N15(2)[K]) and Arg10 (Label_C13(6)N15(4)[R]) were also set as variable modifications; for the tissue pSILAC data, Lys6(Label_C13(6)[K]) was set as a variable modification. A maximum of two variable modifications per peptide was allowed. HCD was selected as the fragmentation type. Peptide length was restricted to 6–40 amino acids, and peptide mass to 600–4000 Da. Glycan searches used the pGlyco-N-Human.gdb and pGlyco-N-Mouse.gdb databases for the cell and tissue datasets, respectively. In the glycan modification settings, phosphorylation of hexose (PhosH) was allowed. The pGlycoSite option "Localized Glycan Must be in GDB" was enabled. Glycopeptide-spectrum matches (GPSMs) were filtered at a false discovery rate (FDR) of 1%. All other parameters were kept at their default values.

### MSFragger-Glyco

The cell and tissue datasets were searched separately with MSFragger-Glyco^27^ in FragPipe v22.0 (MSFragger v4.1). The same *Homo sapiens* and *Mus musculus* databases as above were downloaded from UniProt within FragPipe for the cell and tissue datasets, respectively. Common contaminants and decoy sequences were appended to each database, and isoform sequences were not included. The glyco-N-HCD workflow was loaded with the built-in FragPipe N-glycan databases "Human_N-glycans-medium-252" for the cell datasets and "Mouse_N-glycans-1670-pGlyco" for the tissue datasets. Trypsin specificity was applied, with up to two missed cleavages allowed. Precursor and fragment mass tolerances were set to 10 and 20 ppm, respectively. Carbamidomethylation of cysteine was set as a fixed modification, and oxidation of methionine and acetylation of protein N-termini were set as variable modifications. As in the pGlyco 3.0 search, Lys8 (+8.014199 Da on lysine) and Arg10 (+10.008269 Da on arginine, cell pSILAC data) or Lys6 (+6.020129 Da on lysine, tissue pSILAC data) were added as variable modifications. GPSMs were filtered at an FDR of 1%, and the glycan q-value cutoff was set to 5%.^30^ All other parameters were kept at their default values.

### Integration of GPSMs and pGlycompare quantification

GPSMs from pGlyco 3.0 and MSFragger-Glyco were combined at the MS/MS scan level by taking the union of the two identification results. When the two engines assigned different GPSMs to the same MS/MS scan, the MSFragger-Glyco assignment was retained. The integrated GPSMs were used as input for quantification with pGlycompare. For cell pSILAC data, the light channel was set to "None" and the heavy channel to "K8" and "R10". For tissue pSILAC data, the light and heavy channels were set to "None" and "K6", respectively. Retention time calibration across runs was enabled, and the m/z tolerance for isotopic peak extraction was set to ±20 ppm. Quantification results with FQR < 0.01 were retained.

### DIA data processing

All DIA data acquired in this study were processed in Spectronaut^94^ (v19.2–19.9) without a project-specific spectral library. Label-free total proteome data from cells were analyzed with the directDIA workflow, whereas cell pSILAC total proteome data, cell deglycosylated peptide data and total proteome data from inhibitor-treated cells were analyzed with the "Labeled" workflow.^95^

For these pSILAC datasets, two channels were defined: Channel 1 carried no label, and Channel 2 carried "Arg10" and "Lys8".^95^ Cell data were searched against the human SwissProt database released in September 2024 (20,420 entries). Cysteine carbamidomethylation was set as a fixed modification, and methionine oxidation and protein N-terminal acetylation as variable modifications; for the cell deglycosylated peptide data, asparagine deamidation (Deamidation (N)) was included as an additional variable modification. FDRs were controlled at 1% at both the peptide and protein levels on the basis of Q values, and Q-value filtering was applied to the final data matrix. Spectronaut defaults were retained for all other identification and quantification settings. For the cell deglycosylated peptide data, only sites with a PTM localization probability above 0.75 ^96^ were accepted. Protein iBAQ values^97^ were exported directly from Spectronaut and converted to riBAQ values (in ppm)^58^ by dividing each iBAQ value by the sum of all iBAQ values in the same run and multiplying by 10⁶.

### Apparent Half-life calculation with JUMPt

The mouse tissue and plasma samples used for the *in vivo* glycopeptide measurements in this work were the same as those in our previous proteome turnover study;^36^ the glycopeptide data were newly acquired here, whereas in vivo total-proteome abundances and half-lives were taken directly from that study. All pSILAC-based half-lives newly calculated in this study: intact glycopeptides *in vivo* and *in vitro*, deglycosylated peptides in vitro, and the in vitro total proteome were estimated using JUMPt.^44^ Setting 2 was used, in which a model built on ordinary differential equations is fitted jointly to the free amino acid decay curve and the turnover data to estimate apparent turnover rates. The *in vivo* data had two labeling time points (days 8 and 32 for tissues; days 8 and 16 for plasma) and the in vitro data three. The main parameters were bin_size = 30, hl_tmin_days = 0.03, hl_tmax_days = 500 and the ODE solver ode15s; all other parameters were left at their defaults. Half-lives were not calculated for the glycosylation inhibitor time courses, which were analyzed at the level of labeling kinetics only. Half-lives are reported in days for the in vivo data and in hours for the in vitro data.

Free amino acid decay curves were obtained as described previously.^36^ Briefly, because amino acids released by protein degradation are reincorporated during pSILAC labeling, the heavy fraction of the precursor pool does not follow an ideal step change, and the labeling curve over the pulse must therefore be determined first. Peptides carrying two lysine residues or two arginine residues appear in light, mixed and fully heavy forms during labeling, and the ratio of the mixed to the fully heavy form is independent of the protein synthesis rate. For each pulse duration, this ratio was used to estimate the mean light precursor fraction over the labeling period. Estimates were averaged across all qualifying double-K or double-R peptides separately to generate the lysine or arginine labeling curve, respectively.

As for *in vivo*, only heavy lysine was used for labeling, so the lysine labeling curve was calculated from double-K peptides and supplied to JUMPt. In vitro, cells were labeled with both heavy lysine and heavy arginine; peptides containing both K and R were excluded, and the remaining peptides were split into K-containing and R-containing groups. Each group was fitted separately in JUMPt, using the labeling curve calculated from double-K or double-R peptides, respectively.

H/L ratios were filtered separately within each biological replicate before fitting, and each replicate was fitted independently. For the *in vitro* cell data (intact glycopeptides, deglycosylated peptides and the total proteome), H/L ratios were required at a minimum of two of the 1, 4 and 12 h time points and had to increase monotonically with labeling time; for *in vivo* intact glycopeptides, H/L ratios were required at both time points and had to increase monotonically. For the in vitro deglycosylated peptide and total-proteome data, an L/(L+H) value below the estimated mean light precursor fraction for the corresponding amino acid and pulse duration was replaced by the latter; no such adjustment was applied to intact glycopeptides *in vitro* or *in vivo*. Deglycosylated peptides were reported only when the site lay within an N-X-S/T sequon and the deamidation was localized to that asparagine. For the in vitro total proteome, peptide half-lives below 0.25 h were discarded, repeated measurements of the same peptide within a replicate were averaged, and only peptides quantified in at least two replicates of a given cell line were retained.

For downstream analyses, apparent half-lives were retained separately for each IGP and each deglycosylated peptide, with the results from the K- and R-containing groups merged into a single dataset. For IGPs, the reported half-life is the arithmetic mean across the available biological replicates. For deglycosylated peptides, half-lives of precursors sharing the same modified sequence were first combined by their median, and the reported value is the median across the available replicates. For the *in vitro* total proteome, K- and R-derived peptide half-lives were pooled within each replicate, the median across all peptides of a protein was taken as that protein’s half-life in that replicate, and the reported protein half-life is the median across the available replicates.

### Glycoform-resolved turnover of high-mannose glycans

Glycoform turnover was compared with site-level and parent-protein turnover (Figure 2H) by matching apparent T50 measurements from three layers across the SILAC time-course data of the 12 cell lines. The analysis covered the unmodified high-mannose compositions Hex₅₋₁₀HexNAc₂ (labeled Man5–Man10 by composition). For the IGP layer, only glycopeptides whose composition was exactly Hex₅₋₁₀HexNAc₂, with no NeuAc, Fuc or phosphate, and that were annotated as high-mannose in the source table, were retained. The unit of analysis was a record, defined as one glycosite of one protein, in one cell line, carrying one glycoform. Each record carried three T50 values: (i) the T50 of the parent protein in that cell line; (ii) the T50 of the deglycosylated peptide at that site (Deglyco), taken from PNGase F released peptides that carried deamidation (N→D) on the sequon asparagine and were annotated to a single site; and (iii) the median T₅₀ of the IGPs representing that glycoform. Entries annotated with more than one site were excluded. Within each cell line, IGP T50 values were summarized as the median per protein, glycosite and glycan composition, and Deglyco T50 values as the median per protein and glycosite. Each IGP value was matched to the Deglyco value of the same protein and glycosite and to the parent-protein value of the same protein, within the same cell line, and only records with all three T50 values available were retained. Records from all 12 cell lines were pooled by glycan state and summarized as the median T50 with the interquartile range.

### Glycan classification criteria used in this study

Glycans were classified by their reported compositions. These assignments represent composition-based inferences rather than structural determinations. Compositions were described by the numbers of Hex, HexNAc, NeuAc, Fuc and Phospho, with NeuGc additionally considered in mouse tissues. Each composition was evaluated against the following criteria in order: (1) phosphorylated, Phospho ≥ 1; (2) paucimannose or small, Hex ≤ 3 and HexNAc ≤ 2, with no sialic acid or Fuc; (3) high-mannose, HexNAc = 2 and 4 ≤ Hex ≤ 13, with no sialic acid or Fuc; (4) sialylated, NeuAc ≥ 1 or, in mouse tissues, NeuGc ≥ 1; (5) fucosylated, Fuc ≥ 1; and (6) complex/hybrid, all remaining compositions. Absence of sialic acid was defined as NeuAc = 0 and, for mouse tissues, NeuGc = 0. Each composition was assigned to the first class whose criterion it satisfied, making these classes mutually exclusive. Within the high-mannose class, compositions were further grouped as early (Hex ≥ 9), middle (Hex 7–8) or late (Hex ≤ 6). Where individual compositions are labelled Mann, n denotes the Hex count as a compositional shorthand. Sialylated, fucosylated and complex/hybrid classes were collectively termed processed glycans. In six-sector glycofan plots, phosphorylated and paucimannose-or-small compositions were mapped to NA. This classification was used unless an analysis-specific scheme was specified. For analyses requiring hybrid-compatible and complex-compatible classes (Figures 2K, 4G, 6A–C, S2K and S5A–B; abbreviated as Hybrid-c and Complex-c in all of these except Figure 4G, where they are labelled Hybrid and Complex), a separate composition-based scheme was used. Each composition received a single class under this scheme, independently of its assignment under the general classification above. The numbers of non-core hexoses and non-core HexNAc residues were defined as nc = Hex − 3 and nH = HexNAc − 2, respectively. Compositions were first screened in order, and the following were assigned to the ambiguous class: (1) compositions outside the predefined rules, that is, HexNAc < 2, HexNAc ≥ 3 with Hex < 3, or Hex ≥ 13; (2) phosphorylated compositions (Phospho ≥ 1); and (3) compositions with Hex = 4 and HexNAc = 3, which are compatible with both hybrid and monoantennary complex topologies.

The remaining compositions were classified as follows:

- High-mannose ladder: HexNAc = 2 with no sialic acid and no Fuc; Hex 5–9 was assigned as high-mannose and Hex 10–12 as candidate glucosylated high-mannose.
- Complex: HexNAc ≥ 3 with Hex = 3 or nc ≤ nH (e.g., Hex5HexNAc4: nc = 2, nH = 2).
- Hybrid: HexNAc ≥ 3 with nc > 2nH and nc ≤ 3 + nH (e.g., Hex6HexNAc3: nc = 3, nH = 1).
- Ambiguous: all other compositions, including the remaining HexNAc = 2 compositions and HexNAc ≥ 3 compositions with nH < nc ≤ 2nH or nc > 3 + nH.

For HexNAc ≥ 3 compositions, sialic acid and Fuc counts did not affect the assignment. Consequently, the hybrid-compatible and complex-compatible classes overlap with the sialylated, fucosylated and complex/hybrid classes of the general classification. In the inhibitor heat maps (Figures 2K and S2K), phosphorylated compositions were excluded; the high-mannose, hybrid and complex assignments are unaffected.

### Selection of persistent high-mannose sites

N-glycosylation sites were evaluated separately in each of 12 cell lines (Figure 4A). High-mannose (HM) compositions were defined as Hex₄–₁₃HexNAc₂ with no fucose, sialic acid, or phosphate. A site was classified as persistent HM if it met both criteria in the same cell line. First, at least one Man5–Man9 glycoform at the site had an apparent T₅₀ > 0.03 h and satisfied T₅₀ ≥ T₅₀, ref/F. The reference lifetime (T₅₀, ref) was the T₅₀ of the deglycosylated peptide with an Asn-to-Asp conversion at the same site or, when unavailable, the T₅₀ of the parent protein in the same cell line. The tolerance factor F was derived from the 75th percentile of fold differences between replicate measurements and assigned according to cell line and reference lifetime range. Second, the combined positive label-free intensity of processed glycoforms (the mutually exclusive complex/hybrid, fucosylated, and sialylated classes) accounted for <8% of the summed positive intensity of all glycoforms at that site in that cell line. The denominator included phosphorylated and paucimannose-or-small compositions.

### Ternary analysis of glycoform half-life variation in individual proteins and protein sets

Apparent half-life (T₅₀) variation was quantified at three levels for proteins with sufficient coverage in both the organ and brain-region analyses. Within each tissue, T₅₀ values were compared among glycoforms at the same site (State) and among sites carrying the same glycan composition on the same protein (Site). Across tissues, comparisons were matched by protein, site, and glycan composition (Tissues). For each protein and axis, absolute pairwise differences in log₂ T₅₀ were summarized using nested, equally weighted medians. Each axis score was divided by the sum of the three scores to obtain its relative share (Figure 5A). Absolute pairwise differences were calculated directly from untransformed T₅₀ values in days. For each protein set, the median share among members was divided by the median share among nonmembers on each axis. The three ratios were raised to the power of 2.5 and normalized to sum to one (Figure 5G). For each functional annotation, a one-sided Wilcoxon rank-sum test assessed whether members had higher axis shares than nonmembers using the original protein-level shares. The resulting *P* values were adjusted using the Benjamini–Hochberg procedure separately for each annotation source.

### CD-antigen annotation and RIA analysis

Human CD antigens were annotated using the UniProtKB/Swiss-Prot document "Human cell differentiation molecules: CD nomenclature and list of entries" (cdlist.txt, release 2026_03) and matched to proteins identified in our intact glycopeptide dataset by UniProt accession. For each intact glycopeptide observation in RKO cells (three biological replicates at 1, 4 and 12 h after the SILAC medium switch), relative isotope abundance (RIA) was calculated as the light fraction, RIA_IGP = L/(L + H), using only observations with both channels > 0. For each protein–glycosite–peptide–glycan series within a replicate, H/L ratios were required to increase strictly across time-ordered observations; series with only one valid observation were retained. Protein-level RIA was calculated as RIA_Protein = 1/(1 + median H/L), using valid peptide-level H/L ratios assigned to the same gene in the matched biological replicate and time point, and ΔRIA = RIA_IGP − RIA_Protein. Positive ΔRIA values indicate greater retention of the light-labeled fraction relative to the parent-protein reference, consistent with slower apparent turnover. ΔRIA was summarized per site-specific glycoform (gene, glycosite, glycan composition) by averaging all values within each time point and then across available time points. Glycoforms containing phosphorylated glycans or accounting for < 0.01% of the summed SILAC (H + L) intensity at their glycosite were excluded, and the remaining site-specific glycoforms were ranked by ΔRIA to position CD274 glycoforms within the CD-antigen distribution.

### Exploratory display of PD-L1 N200-like glycosites

Cancer-immunity-related genes (immune checkpoints and their ligands, antigen presentation, NK-cell ligands, complement, interferon and cytokine receptors, immune adhesion, myeloid/lysosomal proteins and tumor-microenvironment immunomodulation) was curated based on GO annotations and used to select proteins in the 12 cell lines (Figures S7G–S7O). Glycoforms were classified as high-mannose (HM) or processed (all other compositions) according to the glycan type in the data tables. For each protein, site, cell line and glycan composition, the median of positive T50 values and the sum of positive LF values were taken across peptide variants. The parental T50 was the total-proteome T50 of the same protein in the same cell line, and T50 values at the 0.03 h fitting limit were retained as 0.03 h and flagged as lower limits. A site in a given cell line was classified as PD-L1 N200-like when a positive parental T50 was available and it met all of the following criteria: 1) at least two HM and two processed compositions had a fitted T50; 2) every HM T50 was no greater than the parental T50; 3) the median processed T50 exceeded the parental T50; 4) the median processed T50 was at least 5-fold the median HM T50; and 5) processed compositions accounted for at least 10% of the summed LF of all compositions detected at that site in that cell line, including compositions detected only in the label-free layer. When a site met the criteria in more than one cell line, one representative cell line was displayed. The eight examples shown in Figures S7H–S7O were selected from these sites by requiring at least three fitted processed compositions and a processed/parental T50 fold of at least 1.2.

### Quantification and statistical analysis of PD-L1 imaging experiments

Cells with a segmented area below the 30th percentile of the time-0 area distribution were excluded from quantification, to remove small, rounded, or fragmentary objects consistent with dying or poorly segmented cells; the threshold was computed separately for each calibration batch (experiments 1 and 2 pooled, experiment 3 alone) because absolute intensity/area calibration differed slightly between imaging sessions. This filter retained 517,686 of 826,211 candidate cells (62.7%) across the 0–8 h analysis window, pooled across all three experiments. Experiments were pooled, giving twelve replicate wells per construct at 0, 4 and 8 h and eight wells at 2 h, since one experiment did not include the 2 h timepoint, for 264 wells total (six constructs × 44 wells). Within each construct-by-timepoint group, pooled across all contributing experiments, well-level outliers were identified by iterative two-sided Grubbs’ test (α = 0.05) on log-transformed ratios; three wells (1.1% of the dataset), all at 4 h, were excluded. All subsequent analyses used the remaining 261 wells. Within each construct, well-level ratios were expressed as a percentage of the mean ratio of the same construct in the same experiment at t = 0. An exponential decay function, y(t) = 100 × e^(−kt), was fit to each construct’s normalized time course by ordinary least squares regression of log (percent remaining) on time, with the intercept constrained to pass through 100% at t = 0; half-life was calculated as ln (2)/k. To test whether a mutant’s decay rate differed from wild type, a linear model was fit to all pooled, filtered wells: log(ratio) ∼ time × construct + time × experiment + experiment, with wild type as the reference construct. P values across the five mutants were adjusted for multiple comparisons using the Holm method; adjusted p < 0.05 was considered significant. All analyses were performed in Python 3.11 (pandas, NumPy, SciPy, statsmodels).

### The GlycoPPT web atlas and Glycofan plot

The GlycoPPT website (https://yslproteomics.shinyapps.io/GlycoPPT/), hosted on the shinyapps.io platform, provides an interactive resource for exploring glycopeptide abundance, site-resolved glycan composition, and apparent glycopeptide lifetime across 12 human cell lines and 15 mouse tissue/plasma sample types. The website supports queries using gene symbols and UniProt accessions and integrates four major functions. (a) Protein Explorer enables comparisons across glycosites within individual proteins and visualization of their sequence and three-dimensional structural contexts. (b) Site Explorer displays glycoform-specific apparent lifetimes and, for selected glycosites in human cell lines, maps observed compositions with Hex ≥ 3 and HexNAc ≥ 2 to broad N-glycan processing stages, while the evidence table retains all observed compositions. (c) Protein Set Explorer supports comparative analysis of user-defined protein lists and functional groups based on Gene Ontology or Reactome annotations. (d) N-Glycan Perturbation visualizes site-resolved labeling and abundance responses to glycan-processing inhibitors in SK-BR-3 and T-47D cells.

A central visualization is the six-blade Glycofan, which jointly represents calibrated glycopeptide abundance, glycan-class composition, and apparent lifetime. To facilitate comparisons across samples, a single calibration factor is estimated for each cell line or non-plasma tissue using the ratio of each matched protein’s relative iBAQ (riBAQ)^58^ in the total proteome to its summed label-free glycopeptide intensity. All glycopeptide intensities in that sample are multiplied by the same factor. To enable the display, plasma data is calibrated indirectly using total-protein mass spectrometry signals.

Within each sample, glycopeptide intensities are then summed on the linear scale for each glycan class, first across glycopeptides at the same site, then across sites on the same protein, and finally across proteins in the selected set. When a glycopeptide maps to multiple candidate sites, its intensity is divided equally among them so that it contributes only once to the protein and protein-set totals. Total fan area scales with log₁₀ (1 + total sample-calibrated glycopeptide abundance), capped at the 95th percentile of the displayed dataset. Relative blade areas show the abundance fractions of the six displayed glycan classes, using their combined abundance as the denominator, and blade colors encode median apparent T₅₀ in the selected mode. A grey arc at the center indicates the fraction of total abundance contributed by phosphorylated and paucimannose-or-small glycans. Users can switch between absolute T₅₀, reported in hours for human cell lines and days for mouse tissues, and protein-normalized T₅₀, expressed as the log₂ ratio of glycoform T₅₀ to the matched parent-protein T₅₀. The website additionally supports comparisons of mapped human–mouse glycosites and structural exploration using experimental PDB structures or predicted AlphaFold models.

The perturbation visualization module uses a separate ten-blade visualization. In this view, blade color indicates the inhibitor-minus-control difference in log₂(H/L). For each blade, normalized H+L signals are summed over the same matched glycoforms separately in the inhibitor and control groups. Blade radius shows the inhibitor-to-control ratio of these sums on a compressed log scale, and a dashed outline marks the 1× control radius. The hybrid-compatible and complex-compatible blades group non-high-mannose, non-phosphorylated compositions by HexNAc count using a classification scheme specific to this module. Download options include figures in PDF, SVG, or PNG formats, where available, together with CSV tables containing plotted values and supporting evidence. An integrated Guide & Methods section provides detailed instructions, visualization principles, analytical methods, and guidance on interpreting the results.

