## Supplemental Data 1 for "An *in vitro* and *in vivo* N-glycoproteome Turnover Atlas Decodes Functional Glycan States"

### Supplementary Figure 1

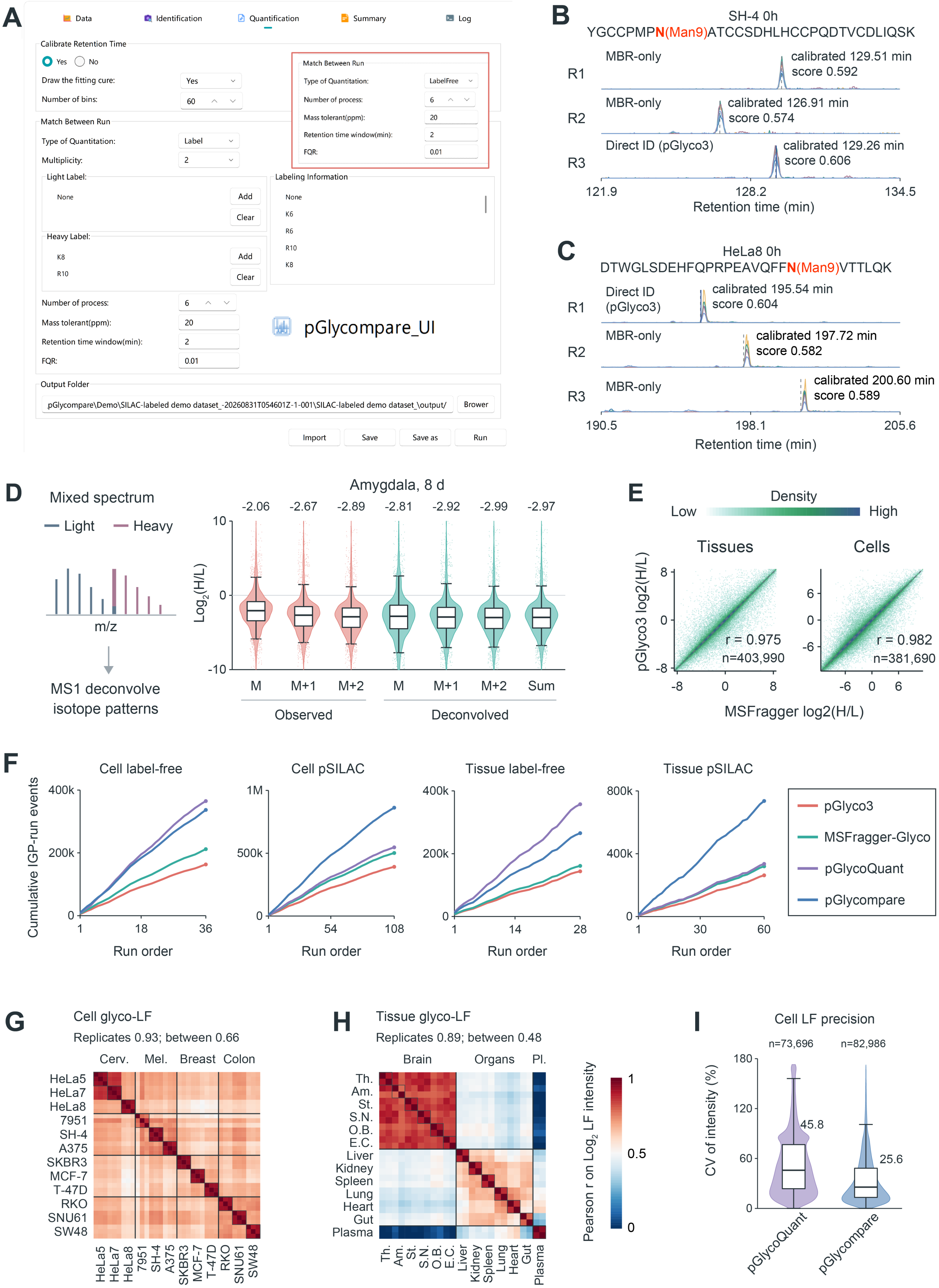

**Figure S1. Developing and benchmarking pGlycompare for intact glycopeptide quantification using DDA mass spectrometry, *related to Figure 1***

(A) pGlycompare interface. The red box marks the label-free settings.

(B and C) Chromatograms of Man9-bearing intact glycopeptides (IGPs) in three replicate runs of SH-4 (B) and HeLa8 (C) cells at 0 h. Dashed lines mark retention times from direct pGlyco3 identification or match-between-runs (MBR) prediction.

(D) Observed and deconvolved heavy-to-light ratios, $\log_2(H/L)$, at the M, M+1 and M+2 isotope peaks and their sum in mouse amygdala at day 8. Numbers indicate medians; whiskers, 5th–95th percentiles.

(E) $\log_2(H/L)$ quantified by pGlycompare with MSFragger-Glyco or pGlyco3 identifications. Color, point density; r, Pearson correlation.

(F) Cumulative IGP–run quantification events across label-free and pulse SILAC runs of cells and mouse samples. Each IGP counts once per run for each tool.

(G and H) Pearson correlations of $\log_2$ label-free IGP intensities across cell lines (G) and mouse sample types (H). Labels give median replicate and between-sample correlations.

(I) Coefficients of variation (CVs) of label-free IGP intensities quantified in all three replicates of a cell line by the indicated tool. Numbers indicate medians.

### Supplementary Figure 2

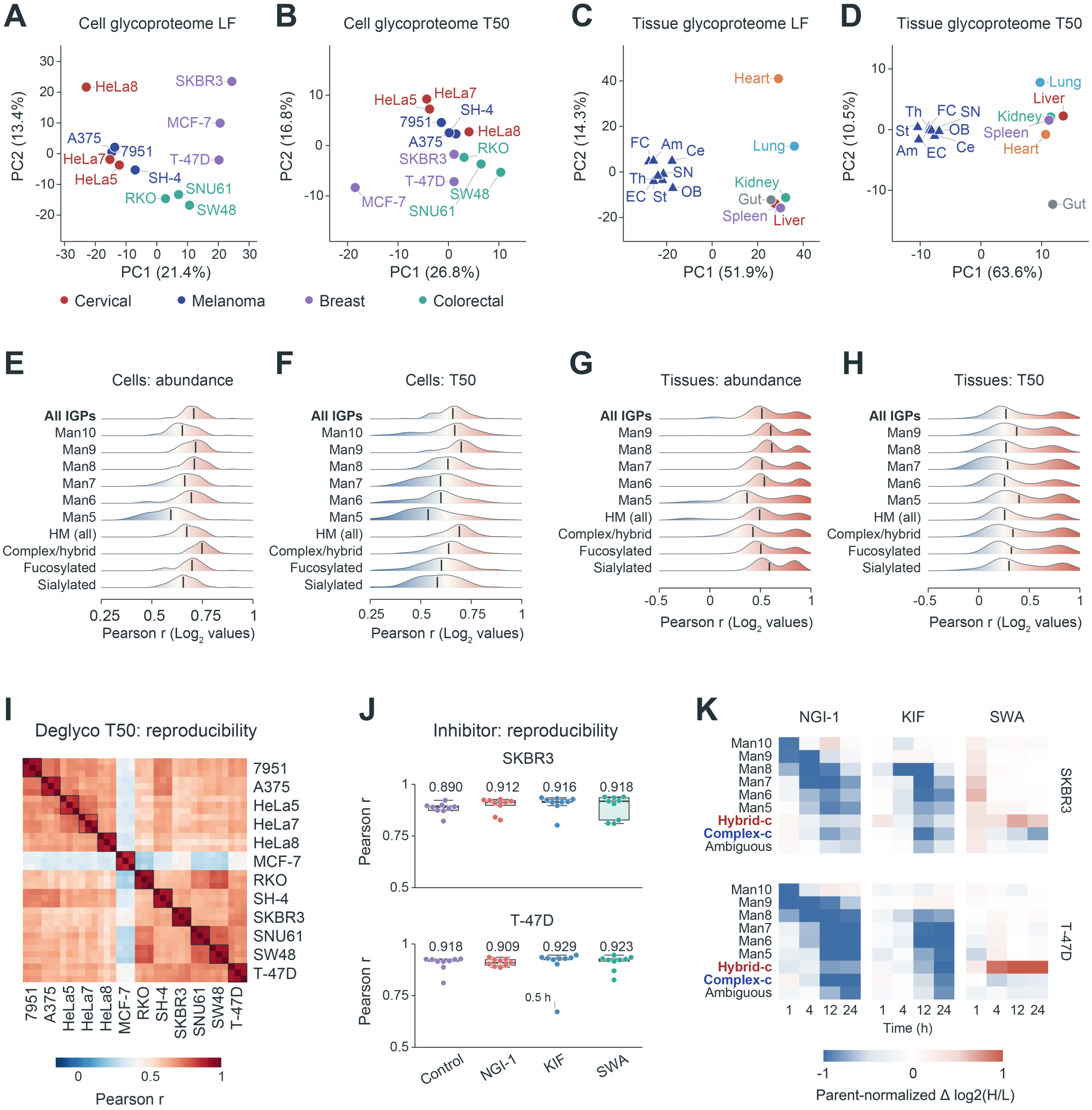

**Figure S2. Glycoproteomic data variation and reproducibility, *related to Figure 2***

(A–D) Principal component analysis of glycosite abundance (A and C) and $T_{50}$ (B and D), summed or median-aggregated from intact glycopeptides (IGPs) quantified in all 12 cell lines or all 14 tissues (plasma excluded). Triangles mark brain regions and circles mark peripheral organs in C and D.

(E–H) Pairwise Pearson correlations between 12 cell lines (E and F) or 15 mouse sample types including plasma (G and H) for $\log_2$ IGP abundance (E and G) or $\log_2 T_{50}$ (F and H), by glycan class. Ticks mark medians. HM, high-mannose.

(I) Pearson correlations of deglycosylated peptide $\log_2 T_{50}$ across replicates. Black boxes group the three biological replicates of each cell line.

(J) Pearson correlations of IGP $\log_2$ heavy-to-light ratios (H/L) between biological replicates in SK-BR-3 and T-47D cells. Each point represents one treatment and time. Numbers indicate medians.

(K) Parent-normalized inhibitor effects at 1, 4, 12, and 24 h. For each IGP, the parent-protein $\Delta\log_2$(H/L) was subtracted from the IGP $\Delta\log_2$ (H/L), where $\Delta$ is inhibitor minus control. Tiles show medians by glycoform class.

### Supplementary Figure 3

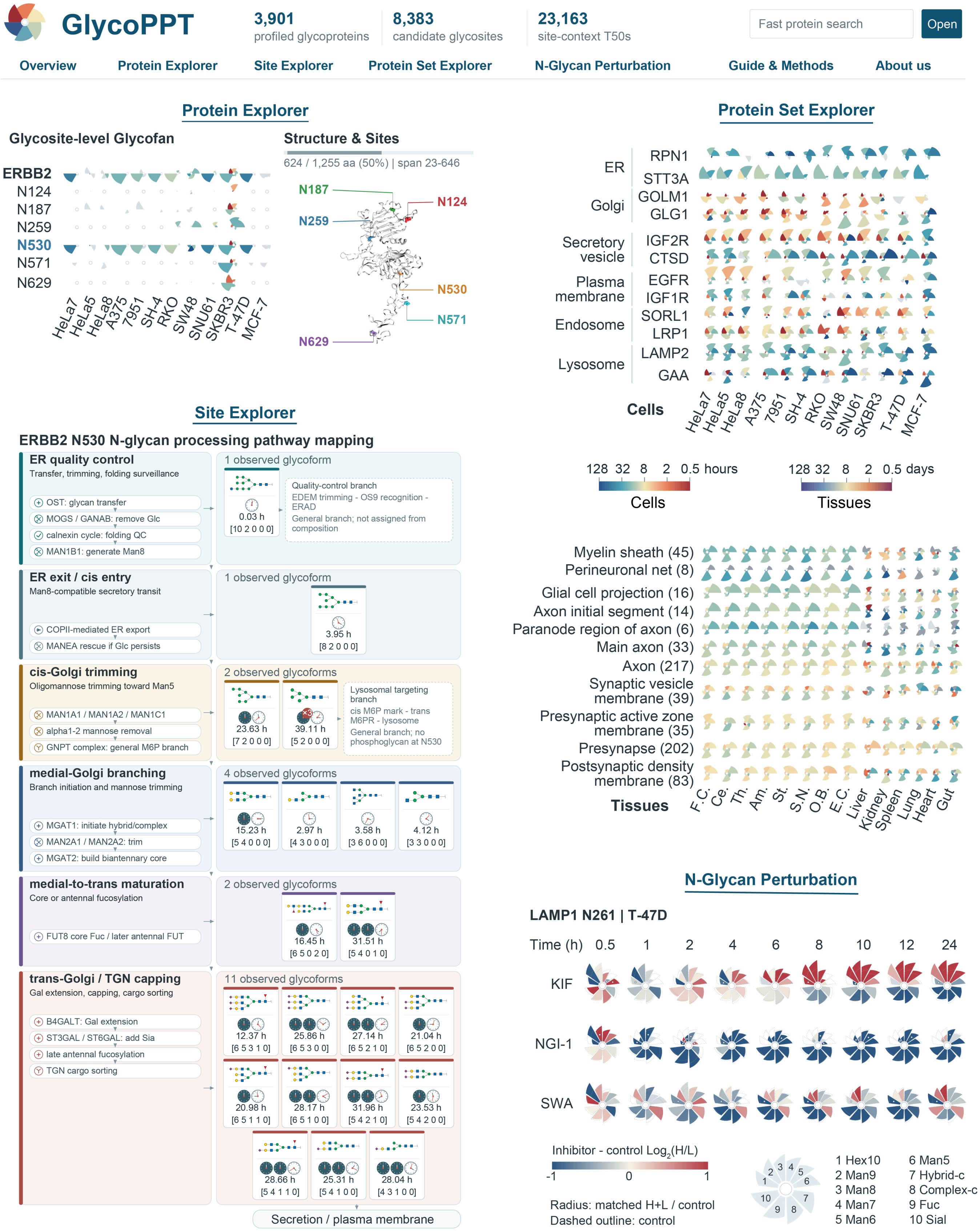

**Figure S3. GlycoPPT Atlas maps site-specific glycoform abundance, composition, and turnover across biological scales, *related to Figure 3***

**Protein Explorer.** ERBB2 glycosite profiles across 12 cell lines and the corresponding sites on an experimental structure of the ERBB2 extracellular domain. **Site Explorer.** Glycoforms detected at ERBB2 N530 in SK-BR-3 cells are mapped by composition to compatible N-glycan processing stages. Each entry gives $T_{50}$ and glycan composition [Hex, HexNAc, NeuAc, Fuc, Phospho]. **Protein Set Explorer.** Glycofans for individual proteins from six subcellular compartments across 12 cell lines (top) and neural Gene Ontology sets across 14 mouse tissues (bottom). Numbers in parentheses give the number of proteins in each set. Brain-region abbreviations as in Figure 1D. **N-Glycan Perturbation.** Ten-blade fans show LAMP1 N261 in T-47D cells treated with kifunensine (KIF), NGI-1, or swainsonine (SWA) for 0.5–24 h. Blade color shows the inhibitor-minus-control difference in the $\log_2$ heavy-to-light ratio (H/L). Blade radius shows matched heavy-plus-light signal relative to control (dashed outline). Hybrid-c and Complex-c denote hybrid- and complex-compatible compositions and can overlap with the fucosylated and sialylated classes (see Methods).

### Supplementary Figure 4

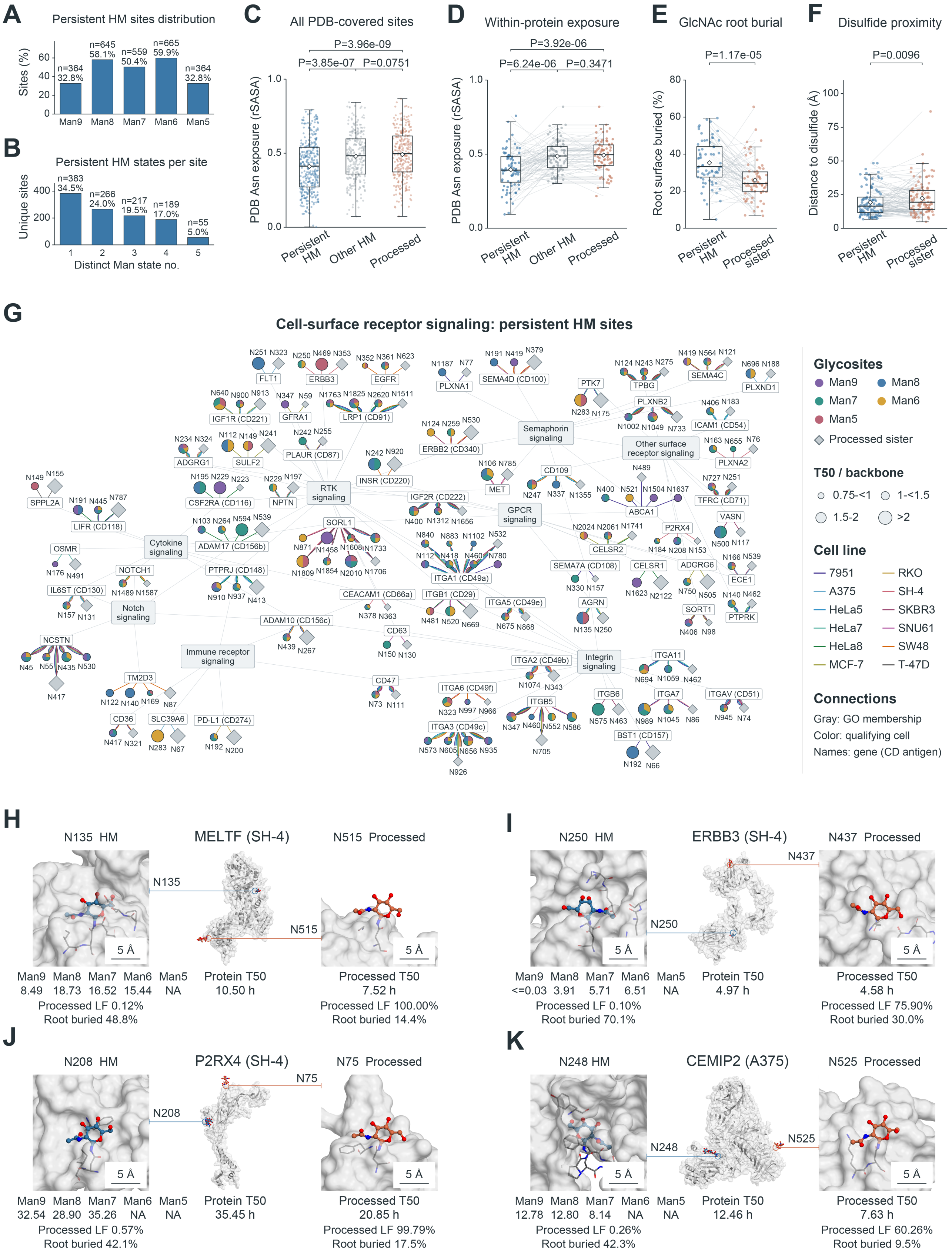

**Figure S4. Glycoform diversity and structural context of persistent high-mannose sites, *related to Figure 4***

(A) Percentage of the 1,110 persistent HM sites qualifying for each Man5–Man9 glycoform. A site can qualify for more than one glycoform.

(B) Number of distinct qualifying Man5–Man9 glycoforms per persistent HM site.

(C and D) Asn rSASA in experimental PDB structures after glycan removal, by site (C) and by site class within 79 proteins (D). Tests are as in Figures 4B and 4C, respectively.

(E and F) GlcNAc root burial (E) and distance from Asn ND2 to the nearest disulfide sulfur (F) at paired persistent HM and processed sites (two-sided paired $t$ tests).

(G) Persistent HM sites and matched processed sites on 66 cell-surface receptor signaling proteins. Sectors identify qualifying Man glycoforms and colored links identify cell lines.

(H–K) Paired sites on MELTF (H), ERBB3 (I), P2RX4 (J), and CEMIP2 (K). Structural views and measurements are as in Figure 4F. Scale bars, 5 Å.

### Supplementary Figure 5

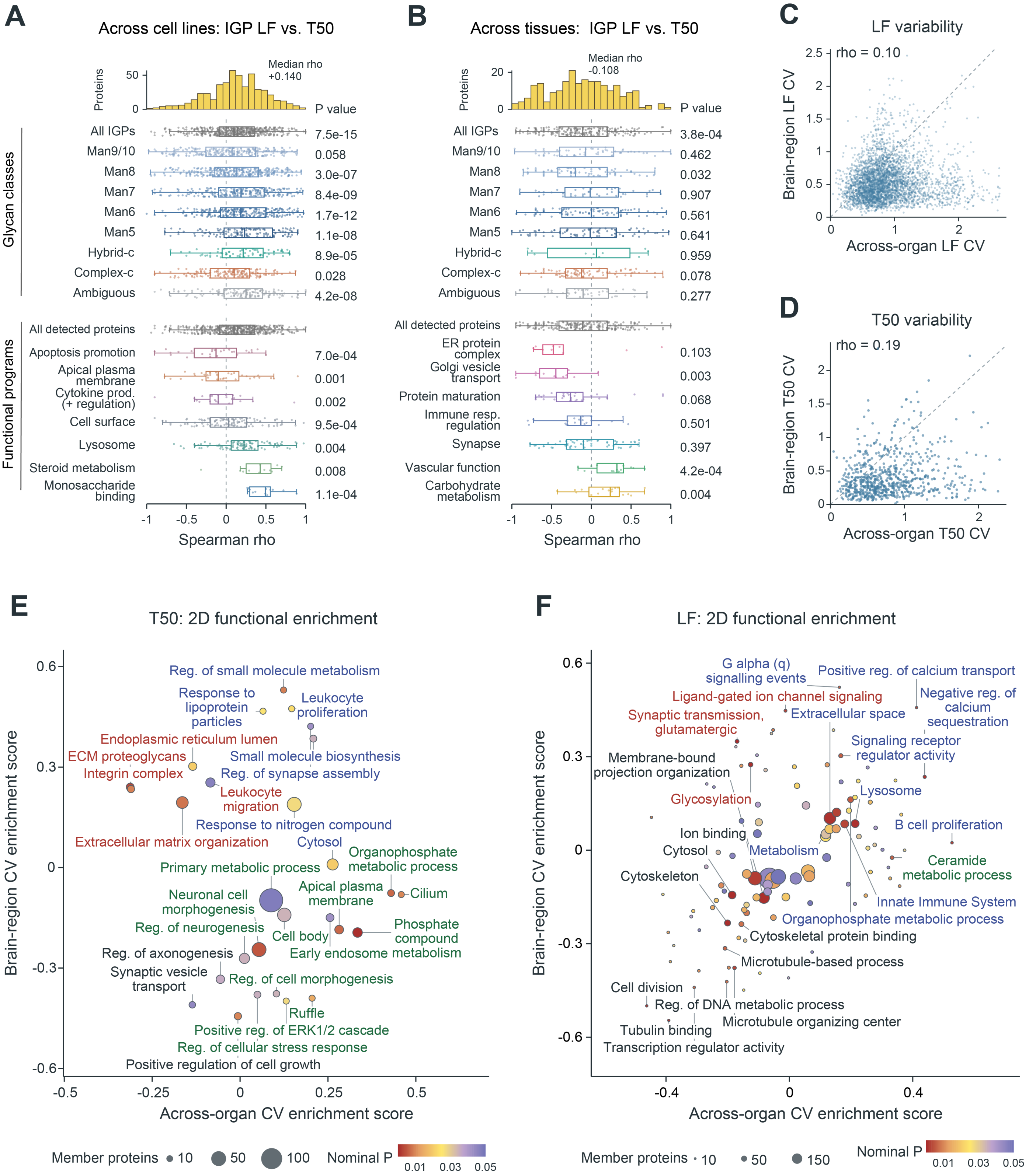

**Figure S5. Correlation between glycoform abundance and half-life across samples and functional enrichment across anatomical contexts, *related to Figure 5***

(A and B) Spearman correlations between intact glycopeptide (IGP) label-free abundance and $T_{50}$ across ≥5 of 12 cell lines (A) or ≥5 of 8 mouse sample types (B, six peripheral organs, plasma, and brain represented by regional medians). Each point is a protein median across IGPs. Two-sided Wilcoxon tests compare protein medians with zero within classes (signed-rank) or functional-group members with nonmembers (rank-sum).

(C and D) Coefficients of variation (CVs) for label-free (LF) abundance (C, 3,570 IGPs) and $T_{50}$ (D, 730 IGPs) across organs and brain regions as in Figure 5H. Each IGP required data in ≥4 contexts per axis. Dashed lines mark equality. $\rho$, Spearman correlation.

(E and F) GO and Reactome enrichment scores for $T_{50}$ CV (E) and LF CV (F) across organs (x) and brain regions (y). Positive and negative scores indicate higher and lower variability in members relative to nonmembers, respectively. Bubble area indicates member count and fill shows nominal P (<0.05, 49,999 permutations). All BH-adjusted q values exceeded 0.05. Label colors indicate x/y score signs (blue +/+, red −/+, green +/−, gray −/−).

### Supplementary Figure 6

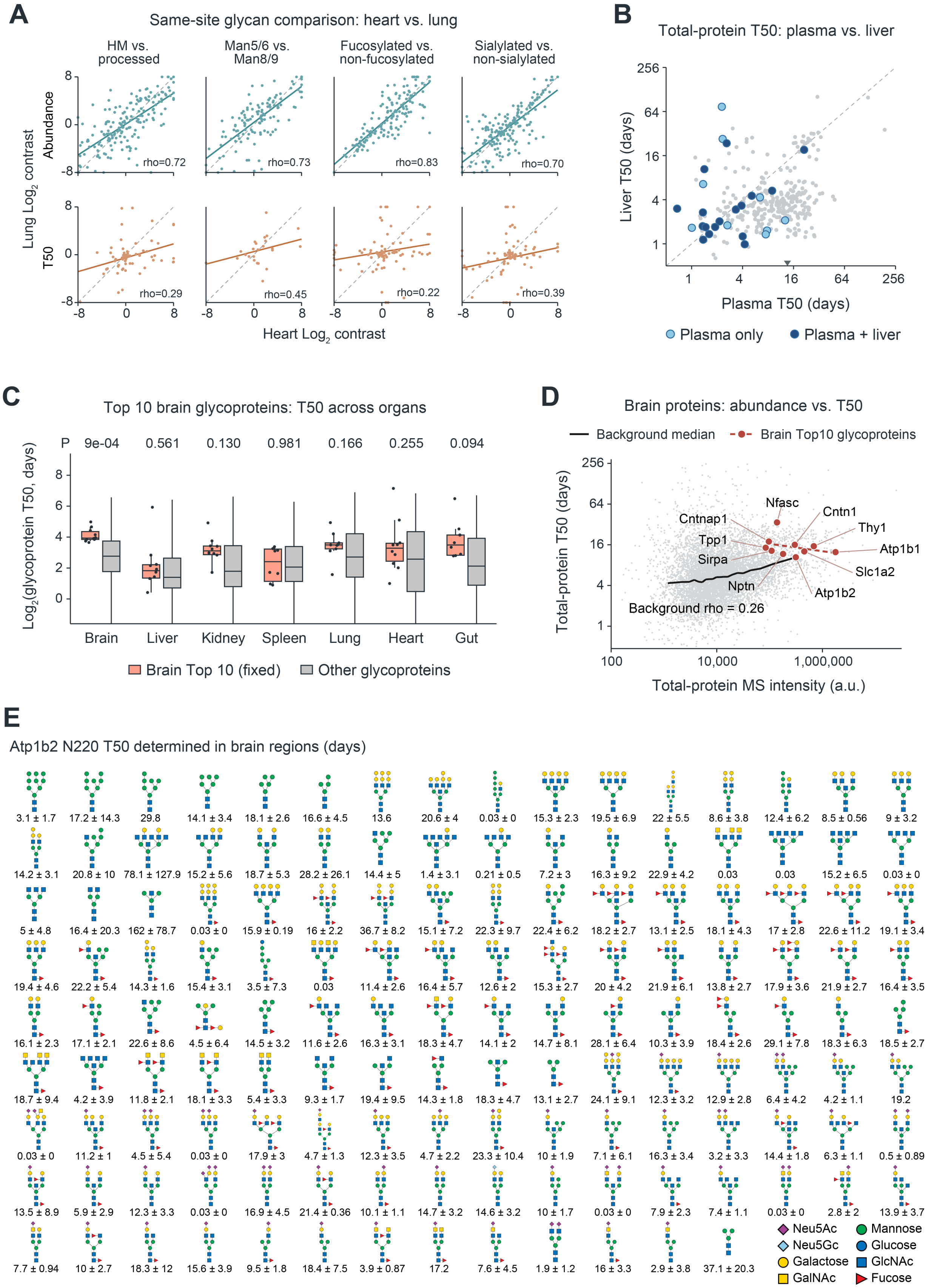

**Figure S6. Comparisons of *in vivo* glycoform and parent-protein turnover among specific tissues, *related to Figure 6***

(A) Within-site $\log_2$ ratios between glycan classes in heart and lung for abundance (top) and $T_{50}$ (bottom). Points are protein medians across matched sites. Solid lines show linear fits and dashed lines mark equality. $\rho$, Spearman correlation.

(B) Parent-protein $T_{50}$ in plasma and liver (from Li et al 2025). Blue marks IGP detection in plasma only (light) or both compartments (dark). Gray marks proteins without detectable plasma IGPs.

(C) Median IGP $T_{50}$ per protein in each organ for the same brain Top 10 (coral) and the remaining glycoproteins (gray). Groups were compared by two-sided Wilcoxon rank-sum tests.

(D) Brain total-protein abundance and $T_{50}$ (from Li et al 2025). Red marks the brain Top 10. Gray marks proteins without a measured brain IGP $T_{50}$. The black line connects background medians across abundance bins. Background rho, Spearman correlation of gray proteins.

(E) Composition-specific $T_{50}$ values for the 141 glycan compositions measured at Atp1b2 N220 (the GlyGen drawing shows one possible structure). $T_{50}$ values are reported in days as the mean ± SD of regional medians.

### Supplementary Figure 7

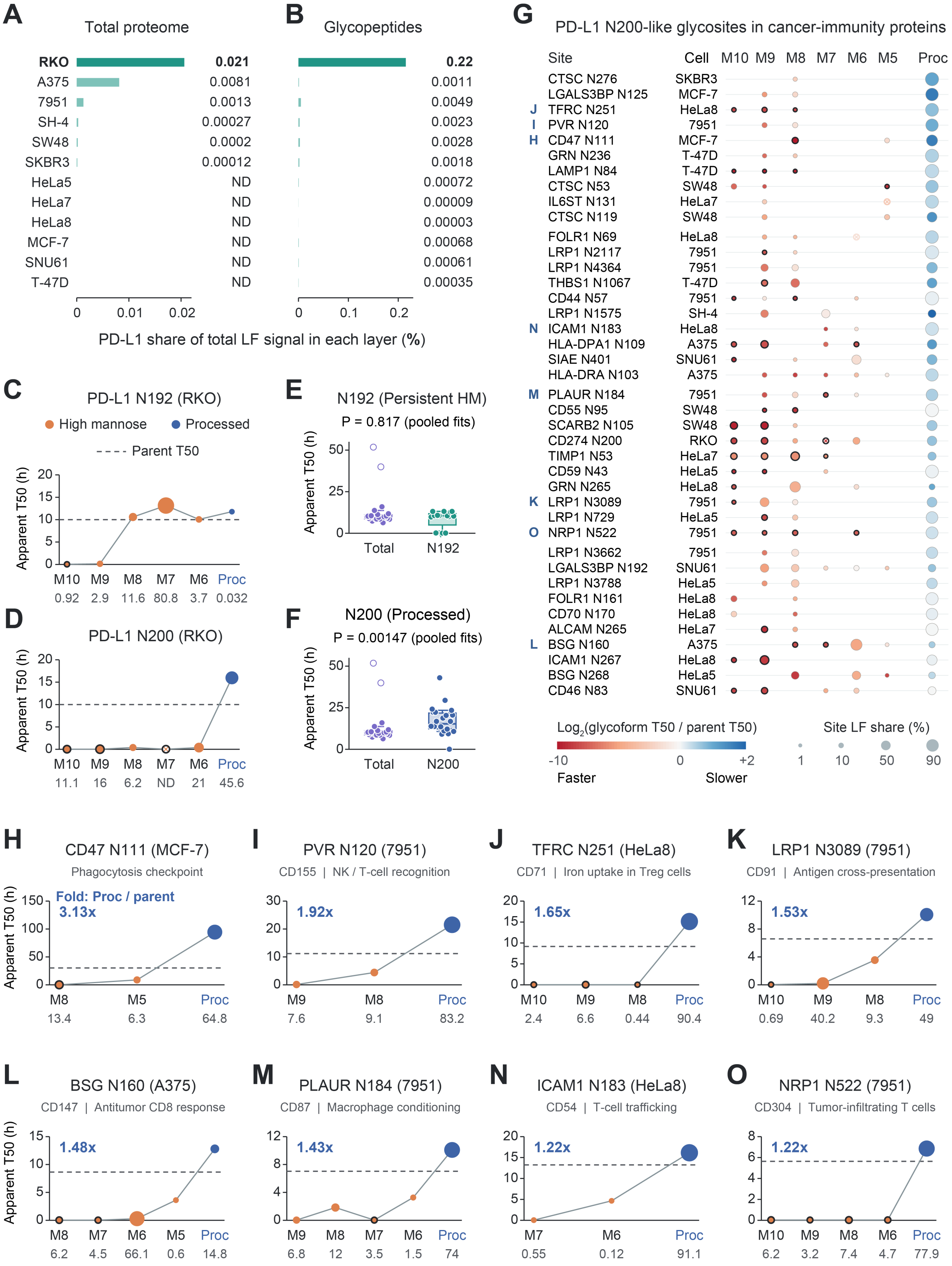

**Figure S7. PD-L1 glycoform turnover and glycosites with a PD-L1 N200-like turnover pattern on cancer-immunity proteins, *related to Figure 7***

(A and B) Percentage of the total-protein (A) or IGP (B) label-free (LF) signal attributable to PD-L1 in each of 12 cell lines. ND, not detected.

(C and D) $T_{50}$ of individual high-mannose glycoforms and median $T_{50}$ of processed glycoforms (Proc) at PD-L1 N192 (C) and N200 (D) in RKO cells. Dashed lines mark parent-protein $T_{50}$. Symbol area and numbers give each glycan state’s share of the site LF signal. Black rims mark the 0.03 h fit limit and crosses mark a fitted $T_{50}$ with undetected LF.

(E and F) $T_{50}$ of PD-L1 peptides from the total proteome compared with all fitted N192 glycoforms (E) or processed N200 glycoforms (F). Each point is one replicate-level fit (two-sided Wilcoxon rank-sum tests on pooled fits). Whiskers extend to the outermost observations within the 10th–90th percentile range. Open circles mark total-peptide fits whose upper confidence limit exceeds 50 times the lower limit. Open triangles mark the 0.03 h fit limit.

(G) Forty sites on 27 cancer-immunity proteins met the criteria for N200-like turnover. Each row shows one glycosite in a representative cell line meeting the selection criteria. Color indicates $\log_2$(glycoform $T_{50}$ / parent-protein $T_{50}$) and symbol area indicates the share of site LF signal. Letters mark the examples in H–O.

(H-O) Glycoform profiles for eight CD-antigen sites selected from G, displayed as in C and D. Fold values give the median processed-glycoform $T_{50}$ divided by the parent-protein $T_{50}$.
